# Inherited regulatory variation links enhancer dysfunction to cellular states in ER^+^ breast cancer

**DOI:** 10.64898/2026.12.08.772278

**Authors:** Shan Li, Arashdeep Singh, Guochong Jia, Charandeep Singh, Sakshi Shigvan, Vishaka Gopalan, Christine Ambrosone, Song Yao, Zhihong Gong, Jonine Figueroa, Mustapha Abubakar, GBHS study team, Tuya Pal, Sonya Reid, Dimple Notani, Wei Zheng, Sridhar Hannenhalli

## Abstract

Genome-wide association studies have identified numerous germline variants associated with breast cancer risk, and most of these variants are in non-coding regions. However, the functional mechanisms by which these non-coding variants contribute to disease susceptibility remain poorly understood, particularly in African-ancestry (AA) women. We sought to identify functional regulatory variants that may contribute to breast cancer initiation and progression and to characterize their cell type-specific regulatory effects. We developed SPARK-BC, an attention-augmented deep learning framework to identify functional enhancer polymorphisms contributing to breast cancer susceptibility in AA women. SPARK-BC identified 10,250 enhancer SNPs (eSNPs) predicted to alter enhancer activity. Approximately 2,400 eSNPs proximal to breast-specific genes distinguished ER^+^ breast cancer cases from controls (auROC = 0.61), of which 827 eSNPs exhibit significant allele frequency difference in ER^+^ tumors. Risk alleles of these 827 ER^+^-specific eSNPs that are associated with either increase or decrease in enhancer activity were respectively linked to complementary oncogenic and differentiation-related programs that together predict malignant progression of precancerous lesions in HTAN. eSNPs mapped to distinct cell types in the tumor microenvironment potentially influence distinct regulatory programs across malignant and stromal compartments, with AP-1 family factors emerging as prominent disrupted candidate regulators across cellular compartments. Notably, malignant cell-specific eSNPs showed preferential associations with the mature luminal state, whereas fibroblast-specific eSNPs were associated with the myCAF state. Together, these findings suggest that inherited regulatory variation may contribute to cellular-state heterogeneity in the tumor microenvironment and breast cancer susceptibility.

## Introduction

Breast cancer is the most commonly diagnosed cancer among women in the United States and many other countries worldwide. Inherited genetic variation plays a fundamental role in determining an individual’s susceptibility to breast cancer. In addition to high- and moderate-penetrance breast cancer predisposition genes, such as BRCA1, BRCA2, PALB2, and CHEK2^1,2^, genome-wide association studies (GWAS) have identified common genetic variants at more than 300 loci associated with breast cancer risk^3–6^. Despite substantial advances in the genetic study of breast cancer, women of African ancestry (AA) remain underrepresented in genomic studies, limiting our understanding of the inherited genetic factors contributing to breast cancer susceptibility in this population. Moreover, although the majority of breast cancer risk-associated variants reside in non-coding regions, the regulatory mechanisms through which these variants influence disease susceptibility remain poorly understood.

Functional studies have shown that breast cancer risk-associated non-coding variants can alter transcription factor binding and enhancer activity, thereby modulating target-gene expression. At the *TOX3* locus, single nucleotide polymorphisms (SNP) rs4784227 alters FOXA1 binding and enhancer activity, leading to reduced *TOX3* expression^7^, whereas rs13074711, a breast cancer risk variant identified in women of African ancestry, modulates c-MYB binding and *TNFSF10* expression in triple-negative breast cancer^8^. Despite the identification of regulatory variants associated with breast cancer risk and increasing recognition of the role of regulatory variation in shaping cellular phenotypes, systematic genome-wide identification and functional characterization of regulatory germline variants contributing to breast cancer susceptibility remain challenging, in part because of the limited availability of computational models capable of directly predicting the functional effects of non-coding variation. Large-scale genome-wide association studies (GWAS) have identified numerous loci associated with breast cancer risk, while subsequent fine-mapping studies, including multi-ancestry analyses, have integrated association signals with functional annotations to prioritize candidate causal variants^9^. However, these approaches do not specifically model the functional effects of regulatory variants, leaving the regulatory mechanisms through which many candidate risk variants influence breast cancer susceptibility unresolved. Thus, computational approaches that directly model the functional effects of regulatory variation are needed to complement GWAS and fine-mapping and facilitate the functional interpretation of non-coding breast cancer risk variants.

To address the aforementioned gaps, we developed SPARK-BC, a sequence-based deep learning framework that predicts enhancer activity and quantifies the regulatory effects of single-nucleotide variation at nucleotide resolution. We applied SPARK-BC to common non-coding genetic variants in women of African ancestry to systematically identify candidate enhancer SNPs (eSNPs) predicted to increase or decrease enhancer activity and evaluate their potential contributions to breast cancer susceptibility. Although women of African ancestry experience a disproportionately high burden of triple-negative breast cancer, ER^+^ breast cancer remains the most common subtype in this population^10^. Moreover, while our initial analysis was agnostic to breast cancer subtype, it revealed that breast-associated eSNPs showed stronger discriminatory performance for ER^+^ than ER^−^ breast cancer, motivating our subsequent focus on ER^+^ disease. We further integrated these variants with genetic, epigenomic, transcriptomic, and single-cell data to investigate their downstream regulatory effects in specific cellular contexts, with a particular focus on ER^+^ breast cancer. Our analyses reveal that ER^+^-associated eSNPs, via disruption of specific transcription factor binding, converge on ER^-^associated regulatory programs and exhibit cell type- and transcriptional state-specific associations across malignant and stromal compartments. Overall, our results suggest that inherited regulatory variations contribute to inter-individual differences in the transcriptional states of multiple cellular compartments in the tumor microenvironment, ultimately affecting ER^+^ breast tumor incidence, progression, and clinical outcome.

## Results

### Roadmap of the study

The goal of our study is to identify putative functional regulatory variants underlying breast cancer susceptibility in AA women. Using H3K27ac ChIP-seq data from human mammary epithelial cells (HMECs) as a proxy for active enhancers, we trained a deep learning model to capture the sequence features of breast enhancers and quantify the regulatory impact of individual SNPs. Using the enhancer model, we next prioritized in silico 8,984,149 non-coding SNPs that were common (minor allele frequency [MAF] ≥ 5%) in populations of African ancestry based on their predicted effects on breast enhancer activity. Similar to our previous study [], our approach combines a deep learning model of enhancer activity with a sliding-window strategy, capturing all candidate SNP positions across an enhancer to systematically identify variants that potentially disrupt regulatory function. (Fig.1, Methods). We termed our approach SPARK-BC (Sequence-based Prioritization of Attention-guided Regulatory Key variants for Breast Cancer). SPARK-BC identified 10,250 enhancer SNPs (eSNPs) predicted to alter enhancer activity by inducing either an enhancer gain or loss via their risk alleles which are enriched in the cancer compared to normal (Figure 1). We further prioritized eSNPs based on their effect size and proximity to various gene sets potentially relevant to breast cancer risk. eSNPs near genes preferentially expressed in breast tissue relative to other tissues (n = 2,428) showed discriminatory performance comparable to that of established GWAS variants for ER^+^ breast cancer (auROC = 0.61 versus 0.62). Focusing on ER^+^-associated eSNPs (n=827), we systematically evaluated their enriched biological pathways, target cell types, disrupted transcription factor binding sites, and potential impacts on distinct cellular states.

**Figure 1.**
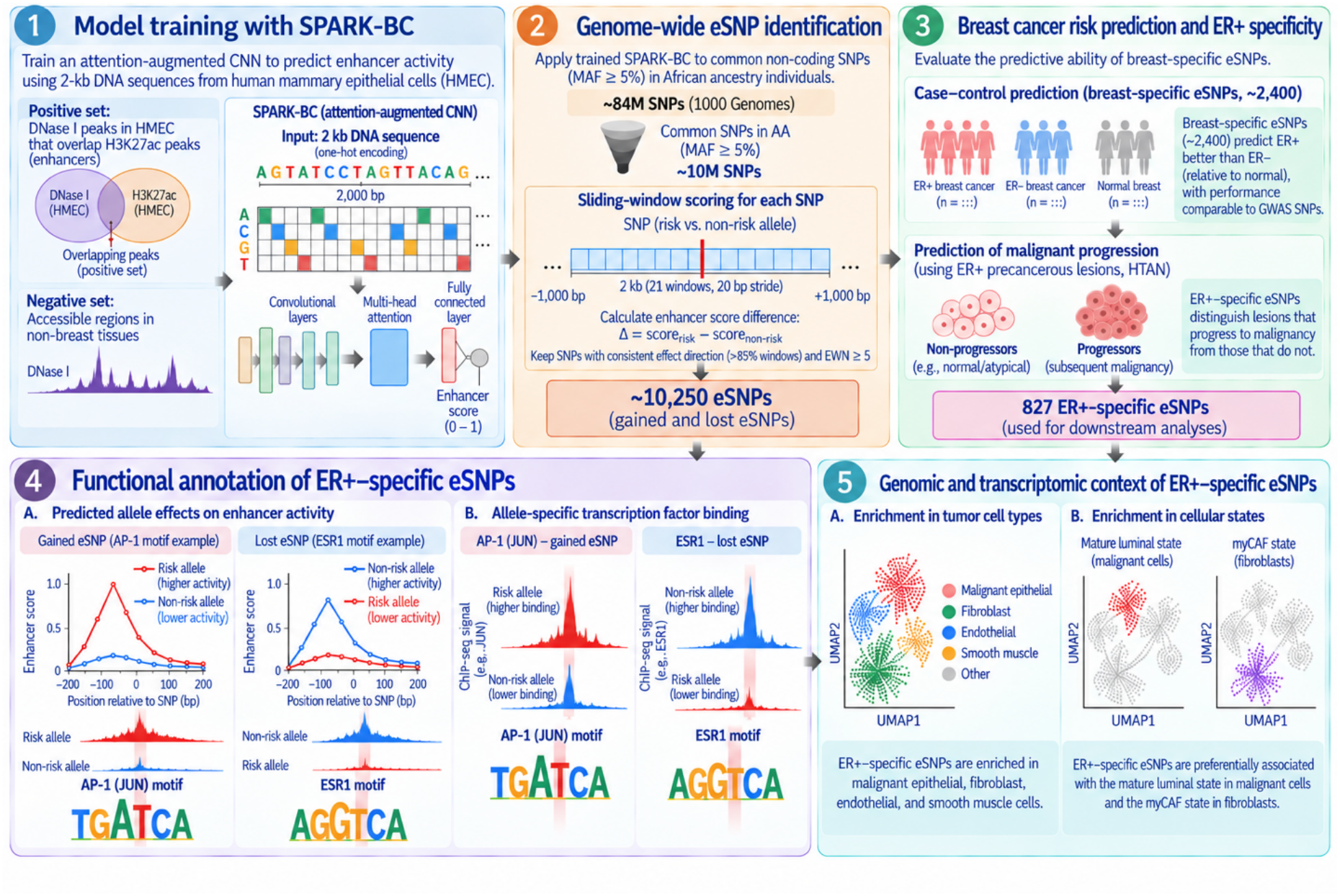
Overview of the SPARK-BC framework for identifying and characterizing enhancer SNPs associated with breast cancer susceptibility. (1) SPARK-BC is an attention-augmented convolutional neural network trained to predict enhancer activity from 2-kb DNA sequences. Positive training regions were defined as DNase I hypersensitive sites (DHSs) in human mammary epithelial cells (HMECs) overlapping H3K27ac peaks in HMECs, whereas accessible regions in non-breast tissues were used as negative examples. (2) The trained SPARK-BC model was applied to common non-coding SNPs (minor allele frequency [MAF] ≥ 5%) in individuals of African ancestry. Allele-specific enhancer scores were evaluated across 21 overlapping 2-kb windows centered around each SNP. Variants showing consistent allelic effects across >85% of windows and altering the predicted enhancer state in at least five windows (essential window number [EWN] ≥ 5) were classified as eSNPs, yielding approximately 10,250 gained or lost eSNPs. (3) eSNPs associated with breast-specific genes (∼2,400 eSNPs) were evaluated for their ability to distinguish ER^+^ and ER^−^ breast cancer from normal controls, and 827 ER^+^-specific eSNPs were further evaluated in premalignant breast lesions for their association with progression to malignancy. (4) ER^+^-specific eSNPs were functionally characterized by assessing allele-dependent changes in predicted enhancer activity and transcription factor binding, illustrated by gained eSNPs affecting AP-1 motifs and lost eSNPs affecting ESR1 motifs. (5) ER^+^-specific eSNPs were further mapped to their genomic and transcriptomic cellular contexts. eSNP-associated genes were enriched in malignant epithelial, fibroblast, endothelial, and smooth muscle cell populations, and associations with cellular states highlighted the mature luminal state in malignant cells and the myCAF state in fibroblasts.

### A deep neural network designed to identify breast enhancers and pinpoint functional single-nucleotide variants

We developed an attention-augmented convolutional neural network (CNN) model, SPARK-BC, to predict enhancer activity in human breast from DNA sequences (Figure 2A). Positive training sets were defined using HMEC H3K27ac peaks (2KB region flanking the peak center) as a proxy for active breast enhancers, whereas negative controls comprised a 10-fold set of pan-cell/tissue-type DNase hypersensitive sites non-overlapping with HMEC H3K27ac peaks to enforce tissue specificity (Methods). The model has five CNN layers and also consists of an attention layer. The CNN layers learn local sequence features that capture Transcription Factor (TF) binding motifs and local combinations of motifs, while the subsequent attention layer dynamically weights these representations to model feature interactions and prioritize informative genomic regions. The model is able to accurately discriminate breast enhancers from accessible background regions, achieving an area under the receiver operating characteristic curve (auROC) of 0.88 (Fig. 2B).

**Figure 2.**
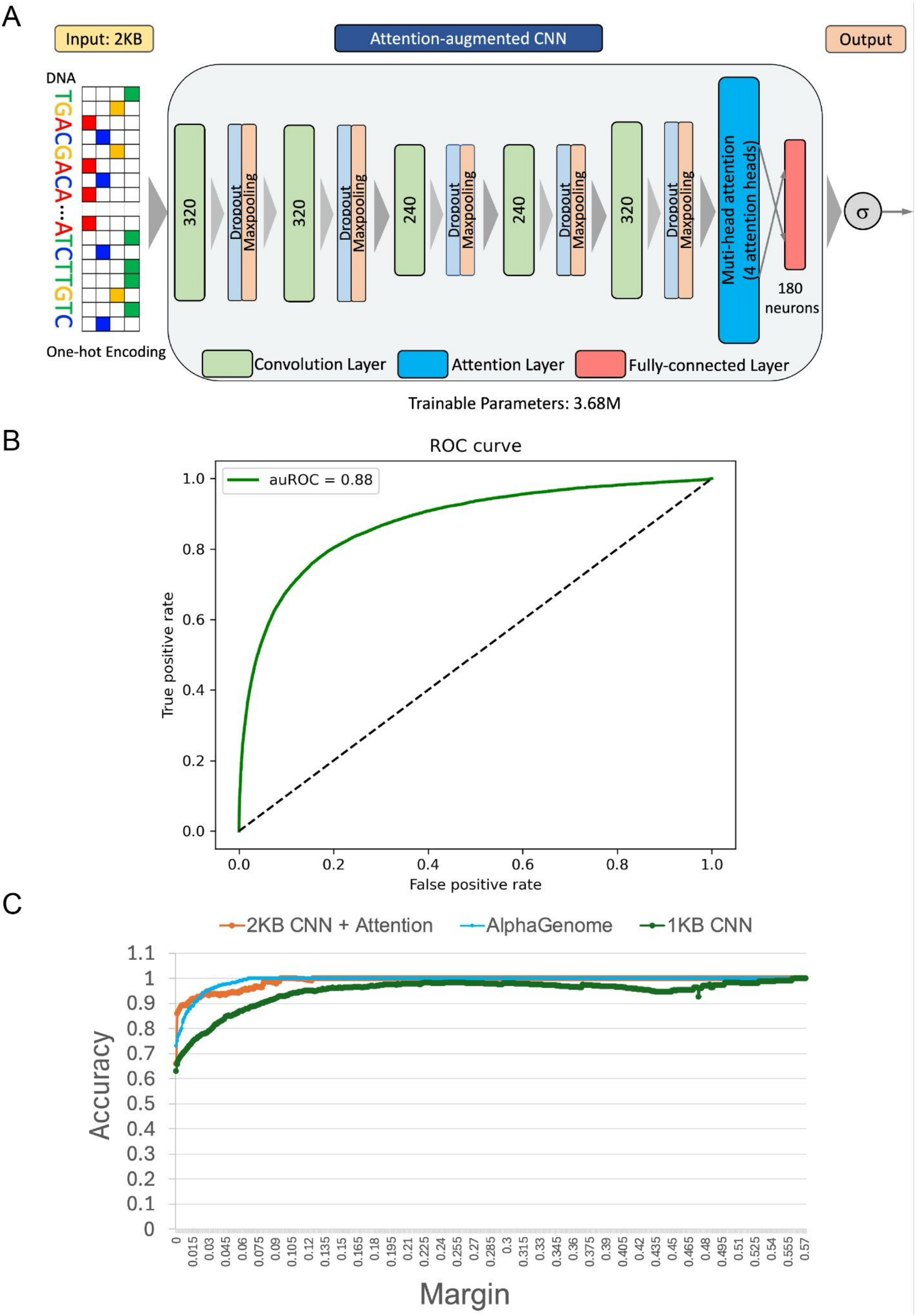
Architecture and performance of enhancer model. (A) The architecture of the deep convolutional neural network. (B) ROC curve of the model in predicting HMEC enhancers. (C) Evaluation of allele-specific enhancer activity predictions using regulatory activity quantitative trait loci (raQTLs)^11^ identified in HepG2 cells. Deep learning models were used to predict which allele of each raQTL exhibits higher enhancer activity. The x-axis shows the margin threshold, defined by the percentile of the absolute difference in predicted enhancer scores between the two alleles, with higher thresholds retaining variants with larger predicted allelic effects. The y-axis shows prediction accuracy, defined as the proportion of raQTLs for which the model correctly predicted the allele with higher regulatory activity. Increasing margin thresholds therefore represent increasingly stringent selection of variants with larger predicted allelic effects. The 2-kb CNN + Attention model corresponds to SPARK-BC, whereas the 1-kb CNN represents our previously developed enhancer model [reference].

To demonstrate that our model architecture not only identifies active enhancers but is sensitive enough to capture single-nucleotide effects on regulatory activity, we applied the same framework to HepG2 cells, for which reporter assay QTL (raQTL)^11^ data were available, enabling direct benchmarking of predicted variant effects against experimentally measured regulatory effects (Fig. 2C). The model accurately predicted allele-specific shifts in enhancer activity with performance comparable to AlphaGenome, notably outperforming it on variants with subtle effect sizes (Figure 2C).

To robustly evaluate a variant’s impact on enhancer activity, we applied a sliding-window strategy across a 2-kb region centered on the SNP, leveraging broader sequence contexts to capture consistent directional effects (Methods). For each window, we calculated the allelic effect (Δ score) as the difference in predicted enhancer activity between the query and non-query alleles (Δ = score_query − score_non-query), with positive and negative values indicating increased and decreased predicted enhancer activity, respectively. Then by aggregating model predictions across all candidate windows overlapping the variant, we determined the ’essential window number’ (EWN)—defined as the count of windows in which the query allele is predicted to drive a substantial gain or loss of enhancer activity relative to the non-query allele at that locus (Methods). A SNP was classified as an activity-gain eSNP (’gained eSNP’) if the query allele consistently yielded positive Δ scores and converted a predicted inactive sequence into an active enhancer in at least five windows (EWN ≥ 5). A SNP was designated as an activity-loss eSNP (’lost eSNP’) analogously (Figure 1, Methods). In summary, SPARK-BC couples an attention-augmented deep convolutional neural network trained on context-specific enhancer architectures with a sliding-window scoring strategy to robustly identify SNPs that significantly modulate enhancer activity.

### Breast-specific eSNPs are associated with ER^+^ breast cancer risk likely through modulating ER binding

Starting from a genome-wide set of 84,802,133 SNPs, we retained 8,984,149 common non-coding variants (MAF ≥ 5%) in African-ancestry (AA) individuals from the 1000 Genome Project to ensure analytical robustness. Applying SPARK-BC to these candidate loci identified 10,250 enhancer SNPs (eSNPs) predicted to alter breast epithelial enhancer activity via allele-specific enhancer gain or loss (see Methods). Next, we applied four complementary strategies to further prioritize and filter variants potentially relevant to breast cancer susceptibility based on their associated genes or predicted regulatory effects. These filtering strategies and their rationale are described next.

1. eSNPs linked to breast-specific genes, defined as genes preferentially expressed in normal breast tissue relative to other normal tissues; molecular programs that are preferentially active in mammary tissue may capture regulatory variation whose functional consequences are particularly relevant to the tissue of origin and the cancer.
2. eSNPs linked to with developmental genes, defined as genes differentially expressed between an early developmental state and differentiated adult breast tissue; tumorigenesis often involves reactivation or co-option of developmental regulatory programs^12^. Such programs may contribute to cellular dedifferentiation and the loss of lineage-specific identities], as well as processes implicated in tumor progression, including increased proliferation, epithelial–mesenchymal transition (EMT), and cell migration^13,14^.
3. eSNPs linked to breast cancer-associated genes, defined as genes preferentially expressed in breast tumors relative to normal breast tissue, as well as genes belonging to a breast cancer–specific multiscale protein system network^15^. These two sets were designed to capture regulatory variants associated more directly with breast cancer–relevant molecular phenotypes and pathways.
4. The 5,000 eSNPs with the largest predicted regulatory effects. Unlike the gene-set-based approaches, this set does not impose prior biological assumptions about the target genes or pathways and instead prioritizes variants based solely on the magnitude of their predicted regulatory effects in a mechanism-agnostic, model-driven manner.

To establish negative controls, we defined two additional sets. The Housekeeping Control Set comprised eSNPs proximal to ubiquitously expressed housekeeping genes and served as a control for regulatory variants associated with broadly active cellular functions. The Random Control Set (Random-eSNPs) comprised 5,000 randomly selected eSNPs and provided a baseline against which enrichment of the biologically informed candidate sets could be evaluated.

We first benchmarked the predictive performance of these eSNP sets in the West African Ghana Breast Health Study^16^ (GBHS; 953 cases and 1,643 controls) using LASSO logistic regression (Methods). Notably, eSNPs proximal to breast-specific genes distinguished breast cancer cases from controls with an auROC of 0.606, comparable to that achieved by a set of 78 established common breast cancer GWAS variants in women of African ancestry^10^ (auROC = 0.612), and substantially higher than the performance of the other eSNP candidate sets (Fig. 3A). Based on these findings, we prioritized breast-specific eSNPs as candidate functional regulatory variants potentially contributing to breast cancer risk for further evaluation. When expanding the risk prediction benchmarking to the full African Ancestry Breast Cancer Genetics (AABCG) Consortium studies^17^ (16,564 cases, 16,590 controls), both GWAS SNPs (auROC= 0.590) and breast-specific eSNPs (auROC = 0.571) showed a modest attenuation in accuracy (Figure S1). Reasoning that breast-specific eSNPs might preferentially drive specific subtypes of breast cancer initiation and progression, we stratified our risk prediction analysis by estrogen receptor (ER) status (ER^+^ vs. ER^-^). Strikingly, these eSNPs exhibited substantially stronger predictive performance for ER^+^ (auROC = 0.61) compared to ER^-^ (auROC = 0.54) breast cancers (Figure 2B), pointing to a potential regulatory linkage between breast-specific eSNPs and the ER regulatory network.

**Figure 3.**
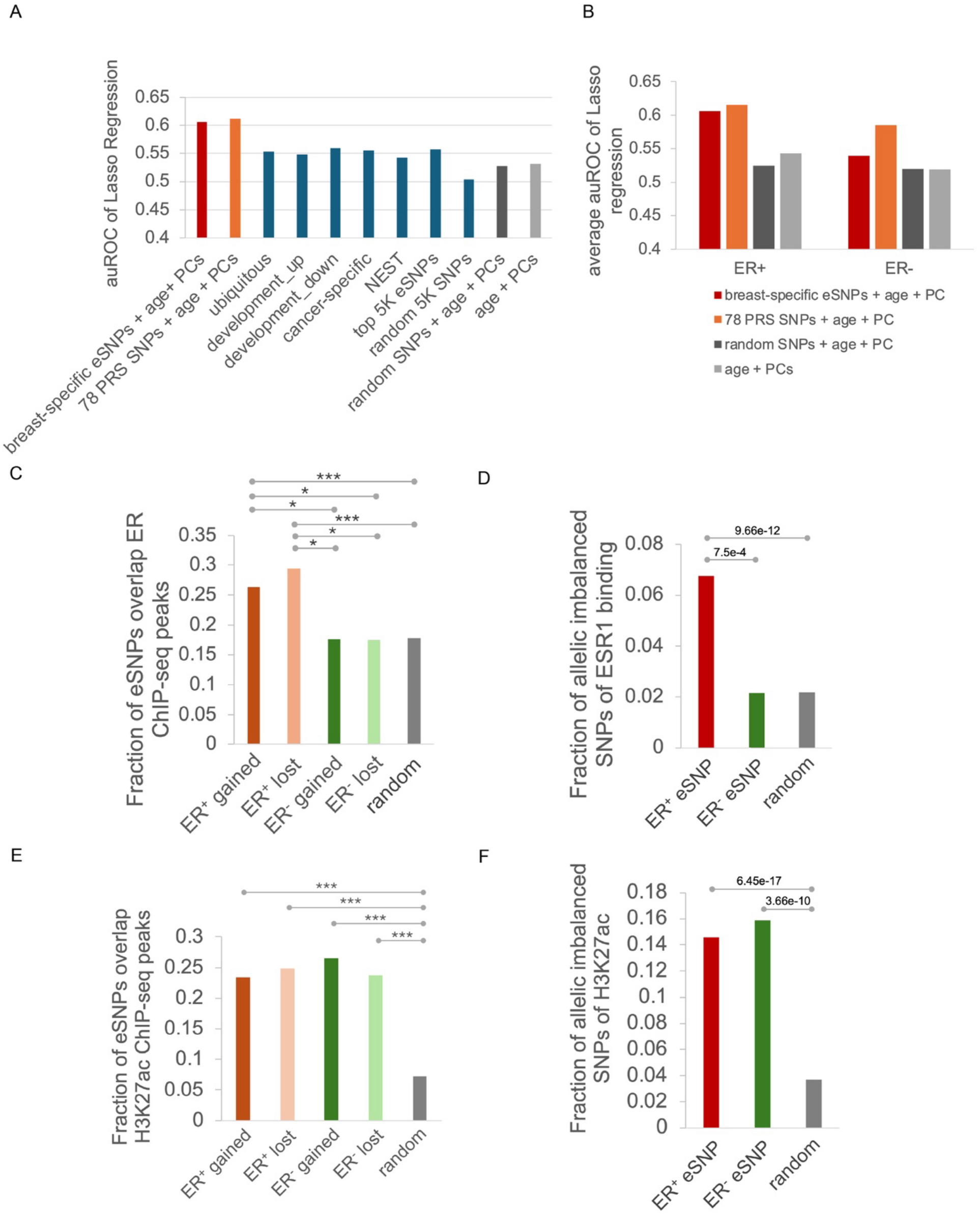
Breast-specific eSNPs preferentially associate with ER^+^ breast cancer and perturb ER-associated regulatory activity. (A) Predictive performance of prioritized eSNP sets for breast cancer case–control status in the Ghana Breast Health Study (GBHS; 953 cases and 1,643 controls). eSNPs proximal to breast-specific genes showed the highest predictive performance among the evaluated eSNP sets (auROC = 0.606), comparable to that of established breast cancer GWAS SNPs (auROC = 0.612). (B) Predictive performance of breast-specific eSNPs stratified by estrogen receptor (ER) status in the African Ancestry Breast Cancer Genetics (AABCG) studies. Breast-specific eSNPs showed stronger predictive performance for ER^+^ breast cancer (auROC = 0.61) than for ER^-^ breast cancer (auROC = 0.54) relative to controls. Breast-specific eSNPs were subsequently classified as ER^+^- or ER^-^-specific based on enrichment of the risk allele in the corresponding breast cancer subtype relative to controls, identifying 827 ER^+^-specific and 233 ER^-^-specific eSNPs. (C) Fraction of ER^+^-specific eSNPs, ER^-^-specific eSNPs, and random control SNPs overlapping ER ChIP-seq peaks. ER^+^-specific eSNPs showed preferential overlap with ER-bound regions compared with ER^-^-specific eSNPs and random SNPs. (D) Allelic imbalance of ER binding at heterozygous ER^+^-specific, ER^-^-specific, and random SNP loci, assessed using ER ChIP-seq read coverage. ER^+^-specific eSNPs showed greater allelic imbalance in ER binding than ER^-^-specific eSNPs and random SNPs. (E) Overlap of ER^-^-specific and ER^-^-specific eSNPs with H3K27ac peaks in breast tumors. (F) Allelic imbalance in H3K27ac ChIP-seq read coverage at heterozygous ER^+^-specific and ER^-^-specific eSNP loci. Despite their weaker association with ER binding, ER^-^-specific eSNPs retained evidence of regulatory activity, including overlap with H3K27ac-marked regions and allele-specific H3K27ac enrichment.

To investigate whether breast-specific eSNPs are associated with modulating ER binding, we first stratified these variants based on allele enrichment in the AABCG studies. Specifically, 827 eSNPs had a significant allele frequency difference (Fisher test followed by Bonferroni corrected FDR <= 0.05) between ER^+^ cases and controls and were classified as ER^+^-specific eSNPs, whereas 233 eSNPs had a significant allele frequency difference between ER^-^ cases and controls and were classified as ER^-^-specific eSNPs. For each eSNP, the allele enriched in the corresponding breast cancer subtype relative to controls was designated as the risk allele. Integrating the predicted direction of regulatory effect, we further categorized these variants into four functional groups: ER^+^ gained (n = 420) and ER^+^ lost (n = 407) eSNPs, which are ER^+^-enriched eSNPs whose risk allele are predicted to cause enhancer gains or losses, respectively, and symmetrically defined ER^-^ gained (n = 119) and ER^-^ lost (n = 114) eSNPs. We next evaluated whether specifically the ER^+^-enriched eSNPs were preferentially enriched for ER binding disruption. Compared with ER^-^ eSNPs and random control SNPs, a significantly larger fraction of ER^+^ eSNPs localized within ER ChIP-seq peaks (Figure 3C). Furthermore, ER^+^ eSNPs displayed a significantly higher degree of allelic imbalance in ER read coverage (Figure 3D), indicating a functional role in disrupting ER binding affinity. Interestingly, while ER^-^ eSNPs did not show preferential impact on ER binding (Figures 3A–B), they retained strong regulatory potential: they frequently overlapped breast H3K27ac peaks (Figure 3E) and exhibited a level of allelic imbalance in H3K27ac read coverage comparable to ER^+^ eSNPs (Figure 3F). These results imply that ER^-^ eSNPs likely modulate enhancer activity through alternative regulatory pathways independent of ER signaling.

### Gained and lost eSNPs may jointly contribute to ER^+^ breast cancer susceptibility through complementary mechanisms

We next functionally characterized the ER^+^ and ER^-^ eSNPs using the genomic region annotation tool GREAT (Figure 4A-B, Methods). In contrast to ER^+^ eSNPs (n = 827), neither the gained (n = 119) nor lost (n = 114) ER^-^ eSNP sets showed significant enrichment for biological processes, potentially owing to the limited number of variants specific to ER^-^ cases. Consequently, we focused our subsequent functional investigations on ER^+^ eSNPs to elucidate their underlying mechanisms in carcinogenesis. Hereafter, unless specified otherwise, "gained" and "lost" eSNPs refer strictly to the ER^+^ gained and lost eSNP, respectively.

**Fig. 4.**
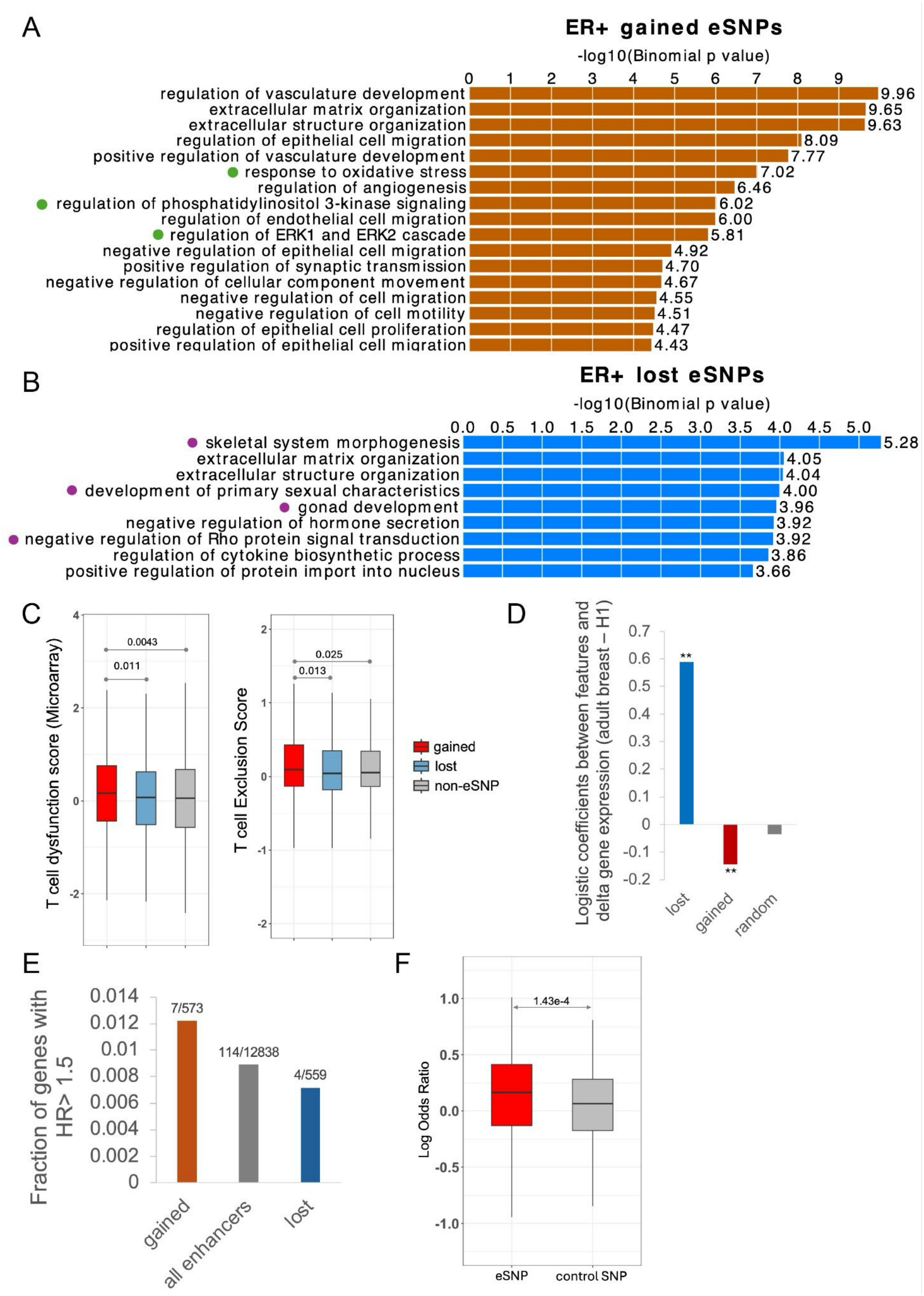
Gained and lost eSNPs are associated with complementary regulatory mechanisms relevant to ER^+^ breast cancer. **A, B,** Biological processes enriched among genes associated with ER^+^-specific gained eSNPs (**A**) and lost eSNPs (**B**), identified using GREAT. Bar lengths represent −log10(*P*), with *P*-values calculated using a one-sided binomial test without correction for multiple testing. Green dots denote biological processes related to immune regulation/suppression, whereas purple dots denote developmental and differentiation-related processes. **C,** T-cell dysfunction and exclusion scores for genes proximal to gained eSNPs, lost eSNPs, and non-eSNP control variants. *P*-values were calculated using a one-sided Wilcoxon rank-sum test. Box plots show the median (center line), 25th and 75th percentiles (box limits), and whiskers extending to the most extreme values within 1.5 times the interquartile range. **D,** Logistic regression coefficients assessing the association between SNP category and the direction of gene expression change between H1 human embryonic stem cells, used as a proxy for an early developmental state, and normal adult breast tissue from GTEx. Positive coefficients indicate that genes associated with the corresponding SNP category are more likely to exhibit higher expression in adult breast tissue than in H1 cells, whereas negative coefficients indicate the opposite pattern. *** indicates *P* ≤ 1 × 10⁻³ based on a two-sided Wald test. **E,** Fraction of genes associated with gained eSNPs, lost eSNPs, or all HMEC enhancers with a hazard ratio (HR) > 1.5 for overall survival in ER^+^ breast cancer. **F,** Association of ER^+^-specific eSNP risk alleles with subsequent malignant progression of premalignant breast lesions. For each eSNP, the y axis shows the log odds ratio (log OR) comparing the odds of subsequent malignant progression among individuals carrying the risk allele with those among individuals not carrying the risk allele. The distribution of log ORs for ER^+^-specific eSNPs was compared with that of matched random SNPs to determine whether eSNP risk alleles were preferentially associated with malignant progression.

Pathway analysis reveals that the gained eSNPs are associated with immune response (Figure 4A), suggesting they may facilitate carcinogenesis by modulating anti-tumor immunity—a mechanism supported by prior studies^18,19^. To test this, we evaluated T cell dysfunction and exclusion scores from the TIDE (Tumor Immune Dysfunction and Exclusion) database^20^ for genes proximal to gained eSNPs relative to those near lost eSNPs and non-eSNPs. Genes proximal to gained eSNPs exhibited significantly higher T cell dysfunction and exclusion scores (Figures 4C), indicating a potential functional role for gained eSNPs in driving immune evasion. In addition, the gained eSNPs are associated with angiogenesis (Figure 4A), a classical hallmark of cancer^21,22^.

In contrast, lost eSNPs were primarily associated with developmental and differentiation-related processes, particularly those related to gonadal development and the establishment of primary sexual characteristics (Fig. 4B). We therefore hypothesized that genes associated with lost eSNPs preferentially contribute to differentiated cellular programs and that reduced enhancer activity at these loci may facilitate a shift toward a less differentiated state. Under this hypothesis, genes associated with lost eSNPs would be expected to show lower expression during early developmental states than in differentiated adult tissue. To examine this possibility, we compared gene expression between H1 human embryonic stem cells, used as a proxy for an early developmental state, and normal adult breast tissue from GTEx. We performed logistic regression using the direction of gene expression change between adult breast tissue and H1 cells as the binary response (1, higher in adult breast; 0, higher in H1 cells), with eSNP category and H1 expression level as predictors (Methods). Consistent with our hypothesis, the lost-eSNP category showed positive regression coefficients, indicating that genes associated with lost eSNPs were more likely to exhibit higher expression in adult breast tissue than in H1 cells, after accounting for baseline H1 expression. In contrast, genes associated with gained eSNPs showed the opposite pattern, with relatively higher expression in H1 cells than in adult breast tissue (GTEx; Figure 4D). Furthermore, survival analysis of TCGA ER^+^ breast tumors using Cox proportional hazards regression revealed that genes associated with gained eSNPs consistently exhibited elevated hazard ratios (HR > 1), indicative of pro-tumorigenic potential, whereas those associated with lost eSNPs consistently showed reduced HRs (HR < 1) (Figure 4E), suggestive of tumor-suppressive functions. Together, these findings suggest that gained and lost eSNPs may collaboratively promote carcinogenesis through complementary mechanisms—simultaneously activating oncogenic pathways and compromising tumor-suppressive programs.

To further evaluate whether gained and lost eSNPs jointly drive ER^+^ breast cancer initiation, we leveraged the Breast Pre-Cancer Atlas dataset from the Human Tumor Atlas Network (HTAN)^23,24^ portal to assess whether these variants can distinguish precancerous lesions that subsequently progress to malignancy from those that remain non-malignant during an average follow-up period of 11 years. For each variant, we calculated the log odds ratio of progressed sample prevalence between risk-allele carriers and non-carriers. Compared to background control distributions generated using minor alleles of random SNPs (Figure 4F), eSNP risk alleles exhibited significantly higher log odds ratios, indicating their selective enrichment in lesions that progressed to tumor (Figure 4F). Notably, an eSNP risk score—defined for a given sample as the mean risk allele dosage across the 827 ER^+^-specific eSNPs (Methods)—achieved an auROC of 0.60 in distinguishing the pre-malignant lesions that progress to malignancy (n=78) from lesions that do not (n=74). This separation indicates that the cumulative burden of ER^+^-specific eSNP risk alleles carries information associated with subsequent malignant progression. In summary, these findings suggest that gained and lost eSNPs may contribute to ER^+^ breast cancer development through complementary regulatory mechanisms.

### eSNPs modulate cell type-specific expression in the tumor microenvironment

While we have identified eSNPs potentially contributing to oncogenesis, it is not immediately clear which cell types in the tissue microenvironments individual eSNPs are most relevant in. To identify which cell types are affected by these variants, we sought to fine-map the gained and lost eSNPs to specific cell types within ER^+^ breast tumors. To this end, we leveraged single-cell transcriptomic profiles of the ER^+^ samples from the human breast cancer dataset GSE176078^25^. We map eSNPs to cell types based on the relative expression of the gene proximal to the eSNP in a specific cell type (Methods). Notably, while these eSNPs are predominantly proximal to malignant cell-specific genes, both gained and lost eSNPs exhibit significant enrichment near genes specifically expressed in stromal populations—including endothelial cells, fibroblasts, and smooth muscle cells—relative to a genome-wide NULL background of HMEC/MCF7 enhancers (Figure 5A). To investigate how eSNPs impact tumor progression through the microenvironment, we first sought to identify the cognate TFs whose bindings are potentially disrupted by the eSNPs across the malignant and stromal cell types. We specifically prioritized TFs whose binding motifs were enriched at eSNP sites, evaluating both reference and alternate allele sequences to prevent allelic bias (Methods).

**Fig. 5.**
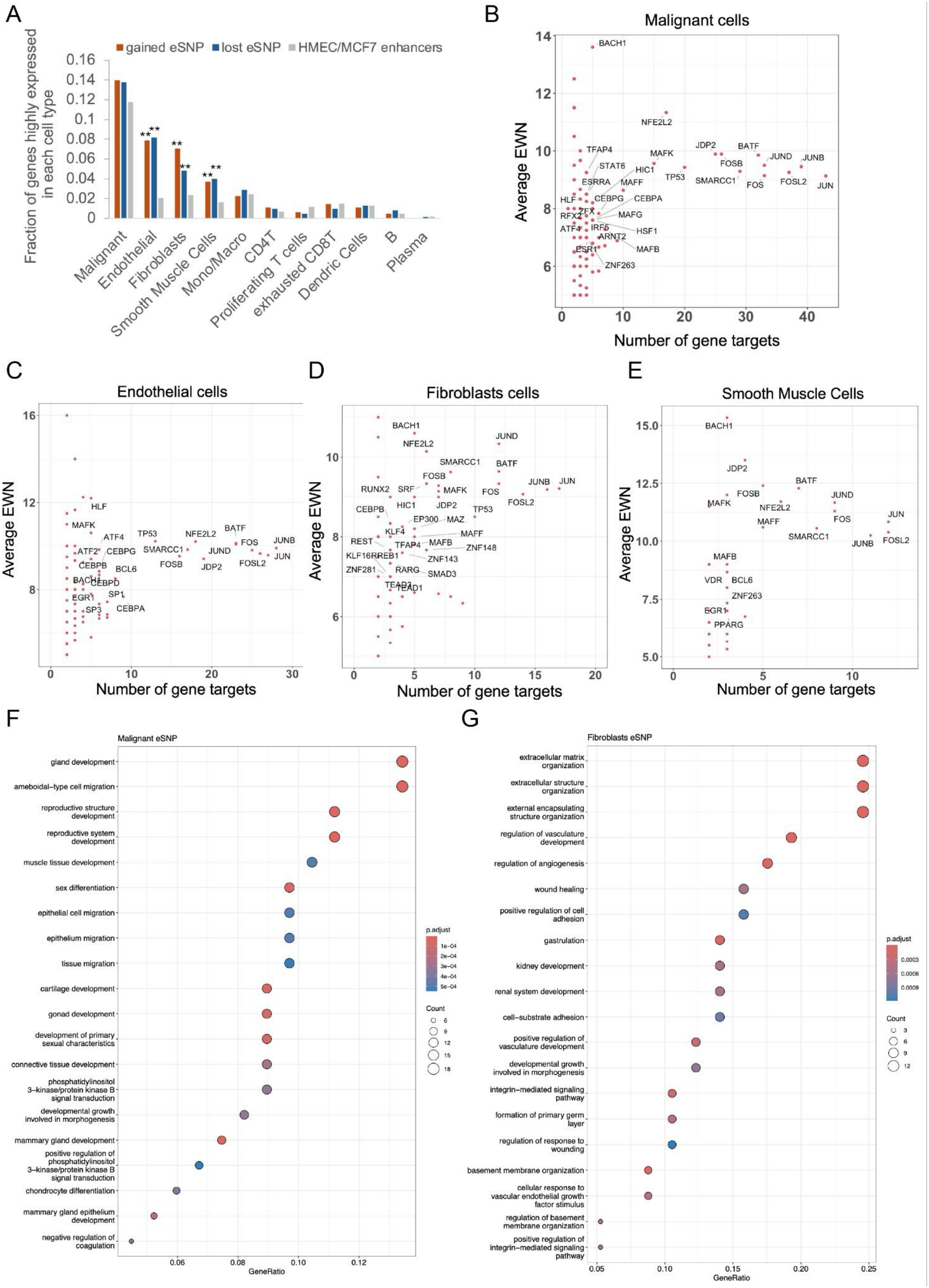
ER^+^-specific eSNPs are associated with distinct regulatory programs across malignant and stromal cell populations. **A**, Enrichment of genes associated with ER^+^-specific gained and lost eSNPs across major cell types in ER^+^ breast tumors. Cell-type preferentially expressed genes were defined using single-cell RNA-sequencing data from ER+ breast tumors. eSNP-associated genes were predominantly distributed in malignant epithelial cells, with significant enrichment in stromal populations, including fibroblasts, endothelial cells, and smooth muscle cells. **B–E,** Relationship between the predicted regulatory effect of eSNPs and the number of putative target genes for enriched transcription factors (TFs) in malignant (**B**), endothelial (**C**), fibroblast (**D**), and smooth muscle (**E**) cells. The *y*-axis shows the mean eSNP effect size for each TF, and the *x*-axis shows the number of putative target genes associated with eSNPs predicted to disrupt the corresponding TF-binding motif. TFs with ≥5 putative target genes and an average essential window number (EWN) ≥7 are labeled. **F-G,** GO biological processes enriched among genes associated with Malignant-associated eSNPs (F) and Fibroblast-associated eSNPs (G). Stromal eSNP-associated genes were predominantly enriched for processes related to angiogenesis and extracellular matrix/structure organization, with fibroblast-associated eSNPs additionally showing enrichment for wound-healing-related processes. GO enrichment was performed using clusterProfiler, and *P*-values were adjusted for multiple testing using the Benjamini–Hochberg method.

Across cell types, TFs belonging to the AP-1 family (e.g. JUNB, JUND, FOSL2, JUN, FOS, BATF) emerged among the most strongly enriched regulators associated with eSNPs. eSNPs affecting AP-1 family members not only exhibited large effects on enhancer activity (average EWN ≥ 7) but were also linked to the greatest number of potential target genes (Fig. 5B–E), highlighting AP-1 as a major regulatory hub susceptible to non-coding genetic variation. This observation is consistent with previous studies demonstrating that AP-1 activity is critical for ER^+^ breast cancer cell proliferation, where AP-1 blockade induces G1 cell-cycle arrest through suppression of cyclin expression and reduced cyclin-dependent kinase activity^26,27^. In addition, AP-1 functions as a signal-responsive transcriptional co-regulator of estrogen signaling by cooperating with Erα (ESR1) at a subset of estrogen-responsive enhancers, thereby facilitating activation of genes including *MYC*^28^. Consistent with this broad regulatory role, AP-1-associated eSNPs were detected across multiple cellular compartments, whereas eSNPs perturbing ESR1 activity were largely restricted to malignant epithelial cells (Fig. 5B–E, TableS1-4). These findings suggest that non-coding variants preferentially target AP-1-dependent enhancer networks as a shared regulatory mechanism across the tumor microenvironment, potentially influencing ER^+^ breast cancer progression.

FOXA1, GATA3, and ESR1 constitute the core transcriptional regulatory circuitry that establishes and maintains luminal epithelial identity in ER^+^ breast cancer^29,30^. Interestingly, although eSNPs in malignant cells directly disrupted ESR1 binding, we observed no evidence for direct disruption of FOXA1 or GATA3 binding motifs. Instead, multiple eSNPs were predicted to modulate GATA3 expression through disruption of upstream signal-responsive TFs, including AP-1 (rs77694322) and EGR1 (rs6602328) (Table S5). These findings suggest that malignant-specific eSNPs may preferentially perturb upstream enhancer regulators rather than directly targeting the lineage-defining transcription factors themselves. Accordingly, our results support a hierarchical regulatory model in which multiple eSNPs in malignant cells converge on signal-responsive TFs, including AP-1 and EGR1, to remodel enhancer activity upstream of the core luminal transcriptional circuitry, thereby potentially influencing GATA3 expression and the downstream luminal transcriptional program.

Consistent with this regulatory model, genes associated with malignant cell-specific eSNPs were significantly enriched for developmental processes related to mammary gland development, gonadal development, and the establishment of primary sexual characteristics (Fig. 5F), reflecting the developmental programs underlying luminal epithelial identity. In contrast to malignant cells, genes associated with endothelial, fibroblast, and smooth muscle cell-specific eSNPs were predominantly enriched for biological processes related to angiogenesis and extracellular matrix/structure organization (Fig. 5G; Fig. S2–S3), consistent with the specialized roles of these stromal cell types in vascular and tissue remodeling within the tumor microenvironment. Notably, fibroblast-specific eSNPs uniquely exhibited enrichment for wound-healing pathways (Fig. 5G), consistent with the observation that cancer-associated fibroblasts (CAFs) adopt transcriptional programs resembling physiological wound healing^31,32^. This finding suggests that these fibroblast-specific eSNPs may preferentially influence fibroblast activation states and their tumor-supportive functions rather than basal fibroblast homeostasis. Collectively, these results suggest that cell type-specific eSNPs preferentially converge on the dominant biological programs of distinct cellular compartments within the tumor microenvironment.

### Cell type-associated eSNPs associate with distinct cellular states in the tumor microenvironment

The association of eSNPs to specific cellular compartments in the tumor microenvironment, detected above, prompted us to investigate whether these cell type-associated eSNPs are associated with specific cellular states across malignant and stromal populations. Toward this, we first obtained cell state-associated gene signatures across malignant, endothelial, and fibroblast cell types from published studies^33–35^. We then quantified the activity of these signatures across individuals in the TCGA ER^+^ breast cancer cases (734 samples) using single-sample gene set enrichment analysis (ssGSEA). We performed linear regression analyses (controlling for tumor purity and age) to evaluate associations between cell type-associated eSNP genotypes and ssGSEA scores representing the activity of cellular states for the specific cell type (Methods). Overall, cell type-associated eSNPs exhibited significantly stronger associations with cellular state scores compared with randomly selected control SNPs (Fig. 6A–C), suggesting that eSNPs may contribute to variation in specific tumor cellular states. Among the evaluated cell states, the mature luminal state of malignant cells and the myofibroblast-like CAF (myCAF) state of fibroblasts showed the strongest associations with their corresponding cell type-associated eSNPs, as indicated by the largest absolute regression coefficients across individuals (Figure 6D). These findings suggest that cell type-associated eSNPs preferentially associate with distinct cellular states within the ER^+^ breast tumor microenvironment, particularly luminal epithelial differentiation programs represented by the mature luminal state, and fibroblast activation programs represented by the myCAF state.

**Fig. 6.**
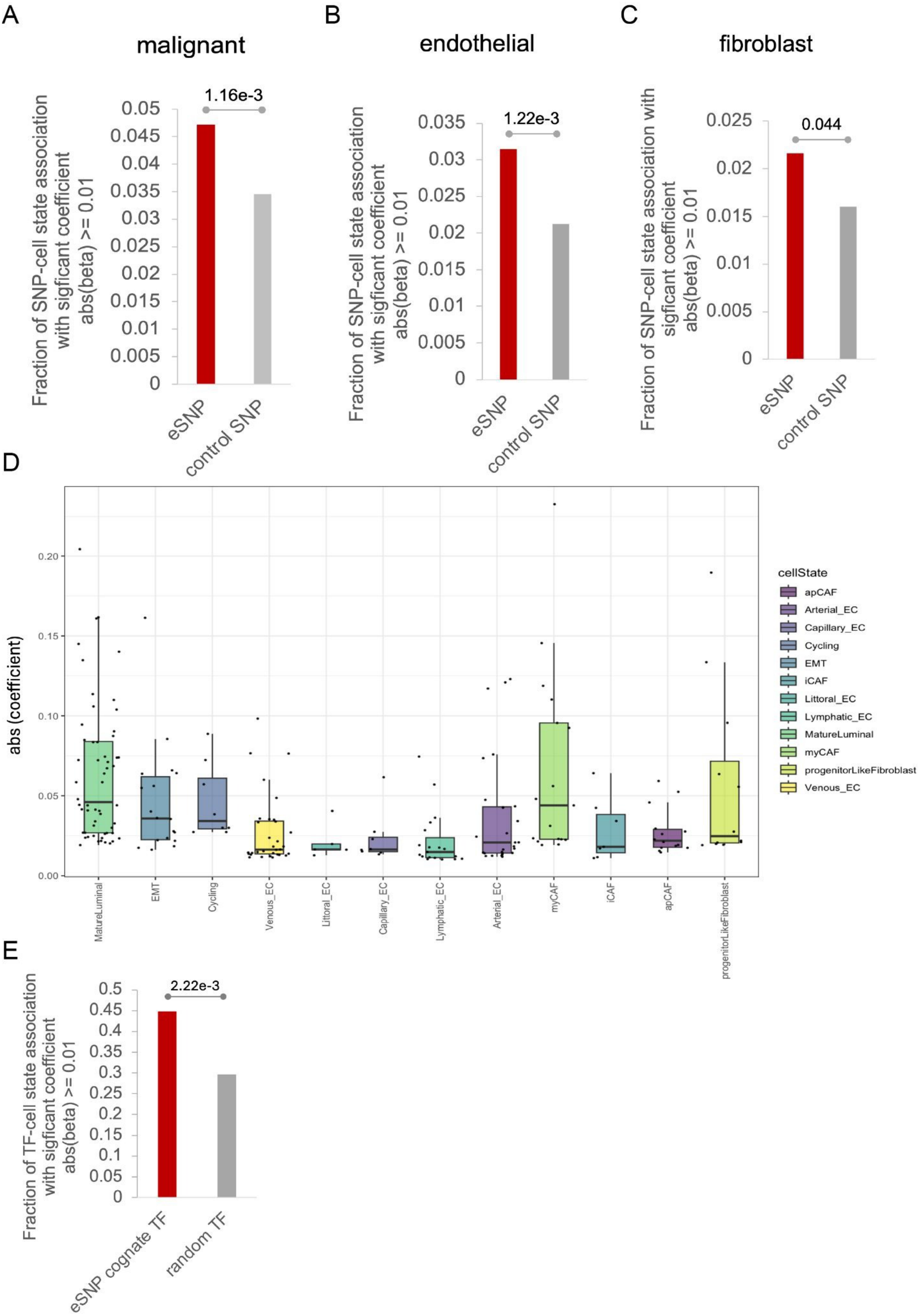
Cell type-associated eSNPs are associated with distinct cellular states in the ER^+^ breast tumor microenvironment. **A–C**, Associations between cell type-associated eSNPs and cellular states in malignant (**A**), endothelial (**B**), and fibroblast (**C**) populations. Cellular-state activity was quantified across TCGA ER^+^ breast tumors using single-sample gene set enrichment analysis (ssGSEA) with published cell-state gene signatures. For each eSNP, linear regression was used to assess the association between risk-allele dosage and the ssGSEA score of each cellular state within the corresponding cell type, adjusting for patient age and tumor purity. The absolute regression coefficients for cell type-associated eSNPs were compared with those of random control SNPs. (**D**) Comparison of eSNP–cell-state associations across cellular states. The mature luminal state in malignant cells and the myofibroblast-like cancer-associated fibroblast (myCAF) state in fibroblasts showed the strongest associations with their corresponding cell type-associated eSNPs, as indicated by the largest absolute regression coefficients. (**E**) Associations between the expression of cognate TFs whose binding motifs are predicted to be disrupted by cell type-associated eSNPs and the corresponding cellular-state scores. Cognate TFs showed stronger associations with cellular-state scores than randomly selected control TFs.

The strong association between malignant cell-associated eSNPs and the mature luminal state is consistent with the enrichment of malignant eSNP-associated genes in developmental processes related to mammary gland development, gonadal development, and the establishment of primary sexual characteristics (Fig. 5F), supporting a role for malignant-associated eSNPs in modulating luminal epithelial differentiation programs. Similarly, the preferential association between fibroblast-associated eSNPs and the myCAF state is consistent with the enrichment of fibroblast eSNP-associated genes in wound-healing pathways (Fig. 5G), suggesting that fibroblast eSNPs may influence activated fibroblast programs within the tumor microenvironment.

Fig. 7 presents an illustrative example (Fig. 7). A lost eSNP (rs56966675:C/T) was mapped to the malignant cell compartment based on the relative expression of its putative target gene AUTS2. The ‘T’ allele was identified as the risk allele based on its higher frequency in ER^+^ tumors. This eSNP, specifically the non-risk ‘C’ allele, was associated with mature-luminal state (regression coefficient = 0.2043, p-value = 2.85e-8). We further ascertained, based on motif analysis (Methods), that the risk ‘T’ allele is associated with decreased ZBTB7B binding. We found that AUTS2 expression is lower in ER^+^ tumor than in normal breast tissue and higher expression of AUTS2 was positively correlated with the mature luminal state across TCGA ER^+^ breast tumors (Spearman ρ = 0.273, *P* = 6.509 × 10⁻¹⁴). Given the established role of ZBTB7B as a master regulator of the luminal epithelial phenotype in breast cancer^36^, these findings suggest that allele-dependent disruption of ZBTB7B binding may lower AUTS2 expression and contribute to disruption in the mature luminal state, potentially affecting the differentiation state of malignant cells (Figure 7).

**Figure 7.**
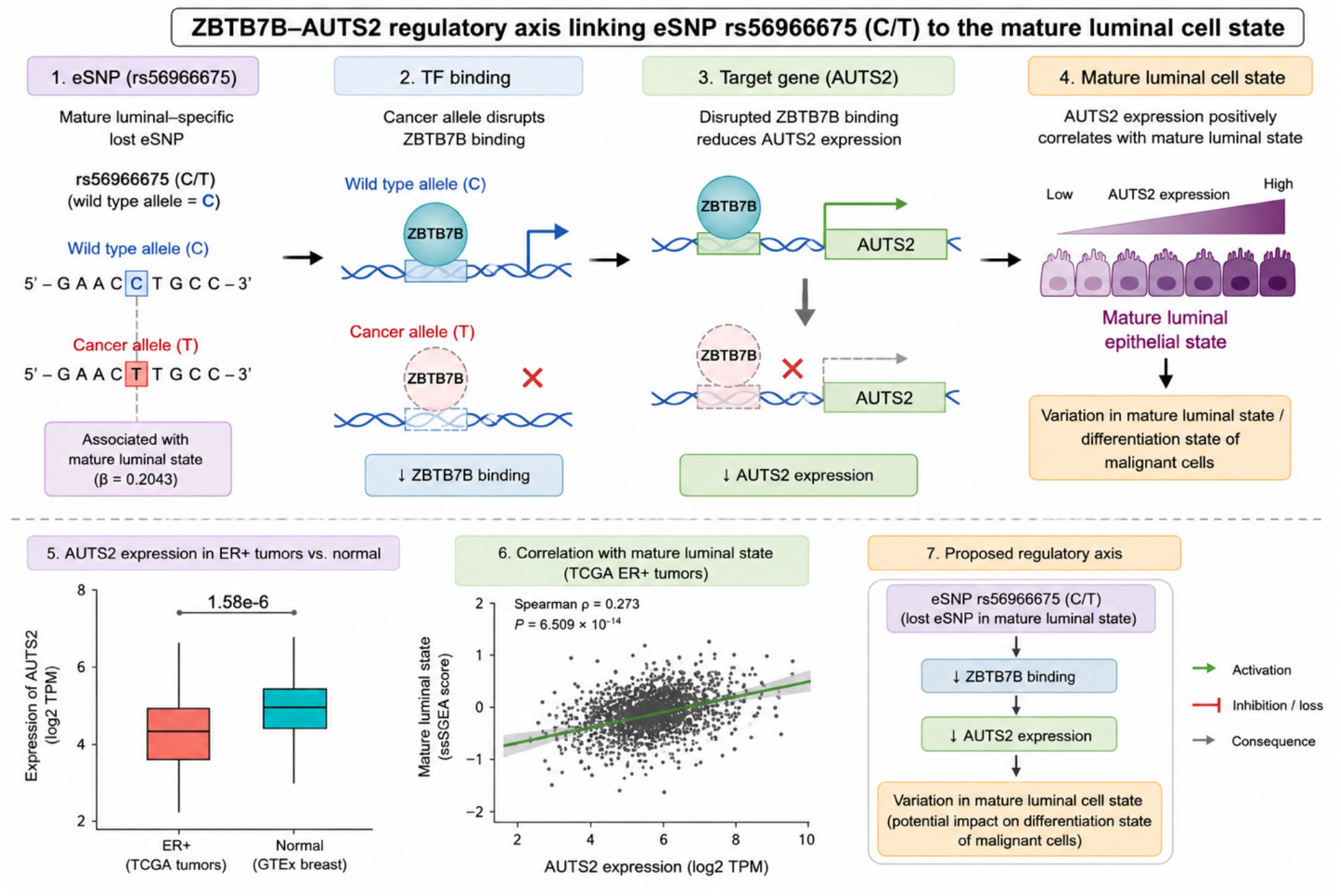
Proposed ZBTB7B–AUTS2 regulatory axis linking the lost eSNP rs56966675 to the mature luminal state in ER^+^ breast cancer. Schematic representation of a potential regulatory mechanism connecting inherited regulatory variation to the mature luminal state in ER^+^ breast tumors. rs56966675 was identified as a malignant cell-associated lost eSNP associated with the mature luminal state, with non-risk-allele dosage positively associated with the mature luminal ssGSEA score (β = 0.2043, *P* = 2.85 × 10⁻⁸). Substitution of the non-risk allele (C) with the risk allele (T) is predicted to decrease enhancer activity and reduce ZBTB7B binding. *AUTS2* was identified as a putative target gene of the rs56966675-containing regulatory region and as a marker associated with the mature luminal state. *AUTS2* expression was lower in ER^+^ breast tumors than in normal breast tissue and was positively correlated with the mature luminal ssGSEA score across TCGA ER^+^ breast tumors (Spearman ρ = 0.273, *P* = 6.509 × 10⁻¹⁴). Together, these observations support a potential regulatory model in which allele-dependent modulation of ZBTB7B binding at rs56966675 may alter *AUTS2* regulation and contribute to variation in the mature luminal state within ER^+^ breast tumors.

Similarly, a gained eSNP (rs78222304:G/C) was mapped to fibroblasts based on the expression of its putative target gene EVA1A, and the ‘risk’ allele ‘C’, with increased enhancer activity, was associated with myCAF state (regression coefficient = 0.2327, p-value = 2.69e-5). We found that the risk allele is likely to have higher affinity for VDR binding. VDR is a functionally active, signal-responsive transcription factor in breast cancer-associated fibroblasts (CAFs), where vitamin D signaling can modulate transcriptional programs related to fibroblast proliferation and immune regulation^37,38^. More recent studies further suggest that vitamin D signaling can modulate CAF activation in the breast cancer microenvironment^39,40^. We observed that *EVA1A* expression was higher in ER^+^ tumors than in normal breast tissue and was positively correlated with the myCAF state across TCGA ER^+^ breast tumors (Spearman ρ = 0.517, *P* < 2.2 × 10⁻¹⁶, Figure S4). Together, these observations nominate potential ZBTB7B–AUTS2 and VDR–EVA1A regulatory axes linking inherited regulatory variation to distinct cellular states in malignant and fibroblast compartments, respectively.

Consistent with the above examples, the expression of potential cognate TFs whose binding is putatively disrupted by cell type-associated eSNPs exhibited significantly stronger associations with cellular state scores compared with randomly selected TFs (Figure 6E, Methods). The enrichment of cell-state-associated signals among these disrupted TFs further supports the regulatory relevance of cell type-associated eSNPs and suggests that genetic perturbation of context-specific TF binding may contribute to variation in tumor cellular states linked to tumor progression.

## Discussion

In this study, we sought to identify regulatory non-coding polymorphisms that may contribute to breast cancer susceptibility and progression in women of African ancestry and to characterize their potential regulatory mechanisms. Women of African ancestry have historically been underrepresented in breast cancer genetic studies, and most established breast cancer susceptibility variants have been identified predominantly through studies of European-ancestry populations. Recent large-scale studies in women of African ancestry have identified both shared and African population-specific risk loci, highlighting the importance of investigating germline regulatory variation in this underrepresented population^10^. By leveraging SPARK-BC, a sequence-based attention-augmented CNN model trained to learn the sequence features of breast epithelial (HMEC) enhancers capable of quantifying the regulatory effects of individual nucleotide changes, we identified enhancer SNPs (eSNPs) at which cancer-enriched risk alleles were predicted to either increase enhancer activity (gained eSNPs) or decrease enhancer activity (lost eSNPs). Notably, eSNPs located near breast-specific genes showed substantially stronger predictive performance in classifying ER^+^ (auROC = 0.61) than ER− (auROC = 0.54) breast cancer relative to healthy control, while achieving performance comparable to that of previously established GWAS SNPs^10^ (auROC = 0.62) (Figure 3B). Furthermore, the 827 ER^+^-specific eSNPs were preferentially enriched for allelic imbalance of ER binding (Figure 3D), while ER^-^-specific eSNPS were not, suggesting that breast-specific eSNPs may have a particular role in ER^+^ breast cancer initiation and progression in AA women through modulation of ER signaling. Consistent with this possibility, an eSNP risk score, defined as the mean risk-allele dosage across the 827 ER^+^-specific eSNPs for each sample, showed discriminatory ability between precancerous lesions that subsequently progressed to malignancy and those that did not (auROC = 0.60). Together, these findings suggest that ER^+^-specific eSNPs may contribute to early ER^+^ breast cancer development, particularly through perturbation of ER associated regulatory programs.

Our analysis suggests that gained and lost eSNPs may collaboratively promote carcinogenesis through complementary mechanisms. Genes proximal to gained eSNPs were associated with higher T cell dysfunction and exclusion scores (Figure 4C), suggesting suppression of adaptive antitumor immunity. Conversely, lost eSNPs were primarily associated with cellular dedifferentiation toward a stem-like state (Figure 4D). Consistently, the target genes of the gained eSNPs were associated with decreased survival, as shown by the high hazard ratios (HR) suggesting a pro-tumorigenic role of gained eSNPs. The putative target genes of the lost eSNPs were associated with improved survival, as evidenced by lower HRs, suggesting an anti-tumor role (Figure 4E). Together, these findings suggest that gained and lost eSNPs act via distinct but synergistic pathways to cooperatively establish a predisposition to ER^+^ breast cancer.

Mapping gained and lost eSNPs to specific cell types in ER^+^ breast tumors revealed that, although these variants were predominantly proximal to genes specifically expressed in malignant cells, both gained and lost eSNPs were also significantly enriched near genes preferentially expressed in stromal populations, including endothelial cells, fibroblasts, and smooth muscle cells (Fig. 5A). Notably, although SPARK-BC was trained on HMEC enhancers, these findings suggest that regulatory sequence features learned from mammary epithelial enhancers may also identify variants with regulatory potential in broader cellular contexts. This may reflect shared sequence determinants of enhancer activity across cell types, while the functional consequences of individual variants are shaped by cell type-specific transcriptional environments. Consistent with this possibility, the identified eSNPs were predicted to disrupt the binding of key transcription factors, with AP-1 family members emerging as prominent candidate regulators across multiple cellular compartments of the tumor microenvironment. Despite these shared regulatory features, the functional programs associated with eSNPs differed across cellular contexts. Genes associated with malignant cell-associated eSNPs were significantly enriched for developmental processes related to mammary gland development, gonadal development, and the establishment of primary sexual characteristics (Fig. 5F), consistent with developmental programs contributing to luminal epithelial identity. In contrast, genes associated with endothelial-, fibroblast-, and smooth muscle cell-associated eSNPs were predominantly enriched for biological processes related to angiogenesis and extracellular matrix/structure organization (Fig. 5G; Fig. S2–S3), consistent with the specialized roles of these stromal populations in vascular and tissue remodeling within the tumor microenvironment.

Interestingly, we did not observe significant enrichment of eSNPs near genes preferentially expressed in immune cell populations. This finding is consistent with the generally immunologically “cold” microenvironment in ER^+^ tumors. ER^+^ tumors typically exhibit lower levels of tumor-infiltrating lymphocytes (TILs), CD8+ T-cell infiltration, immune-related gene-expression signatures, and PD-L1 expression than triple-negative or HER2+ breast cancers^41,42^. While ER-low and some ER-intermediate tumors can have immune infiltration approaching that of ER-negative tumors, strongly ER-positive tend to exhibit lower levels of immune infiltration^43,44^.

Importantly, these cell type-associated eSNPs were also associated with distinct transcriptional states of the relevant cell types in the tumor microenvironment (Fig. 6A–C). Malignant cell-associated eSNPs showed the strongest associations with the mature luminal state, whereas fibroblast-associated eSNPs were most strongly associated with the myCAF state (Fig. 6D), consistent with the corresponding functional programs enriched among their associated genes. Together, these findings suggest that inherited regulatory variation may contribute to inter-individual differences in cellular states within ER^+^ breast tumors through cell type-specific enhancer regulatory networks. More importantly, our results suggest that inherited noncoding variation may influence breast cancer susceptibility not only through malignant epithelial cells, but also through distinct regulatory programs operating across stromal compartments and cellular states of the tumor microenvironment.

## Methods

### ChIP-seq Data processing

The raw data was for ERɑ and H3K27ac ChIP seq and input control, was downloaded in the form of fastq files from ENA EBI (GSE99680, GSE231482). The fastq files were aligned to the human genome (hg19) assembly using bowtie2. The mapped reads (.bam) were filtered for concordantly paired reads, MAPQ >= 25 using samtools *view*. The read group information was added to the mapped reads using picard *AddOrReplaceReadGroups*. The CPM normalized coverage files were generated using Deeptools *bamcoverage*. Peak calling was done for the individual tumor, paired with input control using MACS2 callpeak.

### An attention-augmented deep convolutional neural network model of breast enhancers

We developed an attention-augmented deep convolutional neural network (SPARK-BC) to predict tissue-specific enhancer activity directly from the enhancer DNA sequence. SPARK-BC takes as input one-hot-encoded DNA sequence (A = [1,0,0,0], C = [0,1,0,0], G = [0,0,1,0], T = [0,0,0,1], N

= [0,0,0,0]) of length 2001 bp. The model comprises five convolution layers with 320, 320, 240, 240, and 480 kernels, respectively, followed by an attention layer with four attention heads. Successive convolutional layers integrate sequence features across increasingly large receptive fields, enabling the model to learn higher-order regulatory sequence patterns, whereas the attention layer captures long-range dependencies among sequence features across the 2 kb input sequence. The attention layer is followed by a fully connected layer with 180 neurons, integrating the information from the 2 kb sequence. In total, the DLM has 3,682,633 trainable parameters. We used the Python library Keras version 2.11.0 (https://github.com/keras-team/keras) to implement our model.

Positive training examples were defined using active enhancers in human mammary epithelial cells (HMECs). DNase I hypersensitive (DHS) peaks overlapping H3K27ac peaks were used to delineate active regulatory regions. When multiple DHS peaks occurred within the same H3K27ac peak, they were merged into a single region, and each resulting region was extended to 2 kb centered on the merged region. Enhancers overlapping promoter regions (±1 kb flanking the transcription start site), including all alternative promoters, were excluded from the enhancer set. Overall, we identified 54,796 HMEC enhancers.

To train the model to distinguish active HMEC enhancers from accessible regulatory regions in non-breast tissues, DHS regions from non-breast tissues profiled by the NIH Roadmap Epigenomics Mapping Consortium^45^ that did not overlap the HMEC enhancer set were used as negative training examples. For both positive and negative examples, the forward sequence and its reverse complement were included. Thus, rather than distinguishing enhancers from arbitrary genomic background, SPARK-BC was trained to discriminate active HMEC enhancers from accessible regulatory regions in non-breast tissues.

Genomic regions were partitioned into training, validation, and test sets at a 70:15:15 ratio, with the forward sequence and reverse complement of each region assigned to the same partition to prevent information leakage across datasets. Higher SPARK-BC scores indicate greater similarity to sequence features learned from active HMEC enhancers relative to the non-breast accessible regulatory background. A SPARK-BC score threshold of ≥0.19, corresponding to a false-positive rate (FPR) ≤0.01, was used to classify sequences as predicted active enhancers.

### Effect size of a SNP

To quantify the effect of each SNP on enhancer activity while accounting for potential positional effects within the 2-kb input sequence, we evaluated its predicted allelic effects across multiple sequence contexts using a sliding-window strategy. For each SNP, we generated 21 overlapping 2-kb windows at a stride of 20 bp, such that the SNP occupied positions spanning the central −200 to +200 bp of the input sequence. We restricted the analysis to this central region because sequence variants tend to exert stronger predicted effects on enhancer activity when located near the center of the input sequence^46^ and exhibit greater consistency in the direction of predicted allelic effects across nearby sequence contexts^18^. For each SNP, the allele enriched in ER^+^ breast cancer cases relative to normal controls was designated the risk allele, whereas the other allele was designated the non-risk allele. For each window, enhancer activity was predicted separately for sequences containing the risk and non-risk alleles, and the allelic effect (Δ score) was calculated as the predicted enhancer score of the risk-allele sequence minus that of the corresponding non-risk-allele sequence. Thus, a positive Δ score indicates a predicted increase in enhancer activity associated with the risk allele, whereas a negative Δ score indicates a predicted decrease in enhancer activity.

We defined the essential window number (EWN) as the number of windows in which substitution of the non-risk allele with the risk allele changed the predicted enhancer state. EWN therefore ranges from 0 to 21 and reflects the robustness of the predicted variant effect across local sequence contexts. To further require directional consistency, a SNP was classified as functional, or eSNP, only when the risk allele produced Δ scores in the same direction in >85% of the 21 windows. Specifically, a SNP was classified as a gained eSNP if the risk allele produced positive Δ scores in >85% of the windows and converted a sequence predicted to be inactive into an active enhancer in at least five windows (EWN ≥ 5). Conversely, a SNP was classified as a lost eSNP if the risk allele produced negative Δ scores in >85% of the windows and converted a sequence predicted to be an active enhancer into an inactive sequence in at least five windows (EWN ≥ 5). Thus, gained and lost eSNPs represent variants for which the risk allele is predicted to robustly and consistently increase or decrease enhancer activity, respectively.

### Gene-based prioritization of eSNPs

To prioritize eSNPs potentially relevant to breast cancer susceptibility, eSNPs with an essential window number (EWN) ≥ 5 were assigned to their two nearest genes. Breast-specific genes (n = 1,258) were defined using GTEx study as genes with expression in breast tissue at least 1.5-fold higher than their mean expression across other tissues. Development-associated genes (n = 1,714) were defined as genes with at least twofold higher expression in the H1 human embryonic stem cell line, used as a proxy for an early developmental state, than in adult breast tissue from GTEx following joint quantile normalization of the two expression datasets. Breast cancer-associated genes (n = 2,502) were identified using the gene-level TCGA–TARGET–GTEx RNA-seq expression compendium obtained from the UCSC Xena Browser, in which RNA-seq samples were processed using a common computational pipeline. Following quantile normalization, genes with at least twofold higher or lower mean expression in TCGA breast cancer samples than in normal breast tissue from GTEx (fold change ≥ 2 or ≤ 0.5) were classified as breast cancer-associated genes. Housekeeping genes were defined as genes with similar expression in breast tissue and other tissues in GTEx, with the ratio of breast expression to mean expression across other tissues ranging from 1/1.1 to 1.1, and were used as a control gene set. Independently of gene-based prioritization, the 5,000 eSNPs with the largest EWN values were selected as a control. As an additional control, 5,000 SNPs were randomly sampled from the common non-coding SNPs evaluated by SPARK-BC.

### Allele-specific H3K27ac and ESR1 binding analysis

To evaluate whether SPARK-BC-predicted eSNPs exhibit allele-specific regulatory activity, we analyzed allelic imbalance in H3K27ac and ESR1 ChIP-seq data from primary breast tumors. For an eSNP that is heterozygous in a given sample, we reasoned that differential regulatory activity between the two alleles should be reflected by unequal representation of the alleles among ChIP-seq reads overlapping the variant. Specifically, the risk allele of a gained eSNP is expected to exhibit greater H3K27ac enrichment than the corresponding non-risk allele, whereas the risk allele of a lost eSNP was expected to exhibit reduced H3K27ac enrichment.

For H3K27ac analysis, allele-specific read counts were obtained using GATK^47^ from H3K27ac ChIP-seq data generated from five breast cancer patients (GSE231482)^48^. Read counts at heterozygous eSNP loci were aggregated across samples, and sites supported by at least six total reads were retained for analysis. Allelic imbalance was assessed using a binomial test under the null hypothesis of equal representation of the two alleles. For gained eSNPs, a heterozygous site was considered to exhibit allelic imbalance when the ratio of reads supporting the risk allele to those supporting the non-risk allele was >1.5 and the binomial *P* value was ≤0.01; likewise for the lost eSNPs. Heterozygous sites among random SNPs matched for minor allele frequency were analyzed using the same procedure and served as background controls.

We similarly evaluated allele-specific ESR1 binding using ESR1 ChIP-seq data from 10 ER^+^ primary breast tumors (GSE99680)^49^. Allelic read counts at heterozygous eSNP loci were obtained and analyzed using the same criteria.

### Functional enrichment analysis using GREAT and clusterProfiler

To characterize the biological processes associated with gained and lost eSNPs, we performed functional enrichment analysis using the Genomic Regions Enrichment of Annotations Tool (GREAT; version 3.0.0)^50^. Gained and lost eSNPs were analyzed separately using the single-nearest-gene association rule. A set of 500,000 randomly sampled genome-wide non-eSNPs was used as the background. Gene Ontology (GO) terms supported by at least 10 genes and with an overall Bonferroni-corrected binomial *P* value ≤ 0.01 were considered significantly enriched.

To characterize the biological functions associated with eSNPs mapped to specific cellular compartments, we assigned the nearest gene to each eSNP as its putative target and retained genes preferentially expressed in the corresponding cell type for functional enrichment analysis. Gene Ontology (GO) Biological Process enrichment was performed using the enrichGO function in the R package clusterProfiler, with all genes annotated to GO Biological Process terms in the org.Hs.eg.db annotation database used as the background. Enrichment was assessed using a hypergeometric test, and P values were adjusted for multiple testing using the Benjamini–Hochberg method. GO terms with an adjusted P value ≤ 0.05 were considered significantly enriched.

### Survival analysis

To assess the association between gene expression and overall survival in ER^+^ breast cancer, we analyzed patients with ER^+^ primary breast tumors from The Cancer Genome Atlas Breast Invasive Carcinoma (TCGA-BRCA) cohort^51^. Patients with available gene expression, overall survival, age, and tumor-purity data were included in the analysis (n = 735). Overall survival was defined as the time from diagnosis to death from any cause. For patients who were still alive at their last recorded follow-up, survival time was calculated from diagnosis to that follow-up date. For each gene, Cox proportional hazards regression was performed with gene expression as the predictor and age and tumor purity as covariates using the survival package in R. Hazard ratios (HRs) were estimated per one-unit increase in log2-transformed gene expression, with HR > 1 indicating an association with increased mortality risk and HR < 1 indicating an association with decreased mortality risk. P values were adjusted for multiple testing using the Bonferroni method, and associations with Bonferroni-adjusted P ≤ 0.05 were considered statistically significant.

### Relating eSNP-associated genes to developmental changes in gene expression

To investigate whether genes associated with gained and lost eSNPs exhibit distinct expression patterns across developmental states, we compared their expression between an early developmental state and differentiated adult breast tissue. Given the enrichment of lost eSNP-associated genes in differentiation-related processes, we hypothesized that these genes would be preferentially expressed in differentiated adult breast tissue relative to an early developmental state. Because transcriptomic data from human fetal breast tissue were not available, gene expression profiles from the H1 human embryonic stem-cell line were used as a proxy for an early developmental state and compared with adult normal breast expression profiles from GTEx. H1 and GTEx breast expression profiles were jointly quantile-normalized to reduce systematic differences in expression distributions between datasets.

For each gene, the direction of expression change was defined by comparing its expression in adult breast tissue with that in H1 cells. The response variable, Δg, was binary, with Δg = 1 indicating higher expression in adult breast tissue than in H1 cells and Δg = 0 indicating lower expression in adult breast tissue than in H1 cells. Logistic regression was performed using the glm function in R as follows:

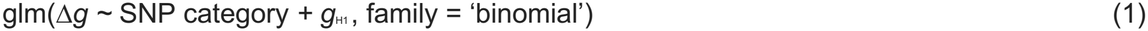

where SNP category is a binary variable indicating whether a gene is associated with the SNP set being tested, and *g*_H1_ represents the expression level of the gene in H1 cells. Separate models were fitted for gained eSNPs, lost eSNPs, and random SNPs. A positive coefficient for SNP category indicates that genes associated with the corresponding SNP set are more likely to show higher expression in differentiated adult breast tissue than in the early developmental state represented by H1 cells, whereas a negative coefficient indicates that they are more likely to show higher expression in the H1 developmental proxy than in adult breast tissue.

### Tumor classification analyses using eSNPs

To evaluate the ability of different sets of risk variants to distinguish breast cancer cases from controls, we fitted LASSO-regularized logistic regression models using the cv.glmnet function in the R package glmnet. Model performance was evaluated using 10-fold cross-validation in the African American Breast Cancer Genetics (AABCG) cohort, with age and the first five genetic principal components included as covariates.

To assess whether ER^+^-specific eSNPs could distinguish premalignant breast lesions that subsequently progressed to malignancy from those that did not, we analyzed samples from the Breast Pre-Cancer Atlas cohort of the Human Tumor Atlas Network (HTAN). Genotypes in the HTAN samples were imputed using Minimac4 through the Michigan Imputation Server^52^. Following imputation, we calculated an unweighted eSNP risk score for each sample based on the ER^+^-specific eSNPs with available genotype information. The risk score was defined as the mean risk-allele dosage across these eSNPs, calculated as the sum of risk-allele dosages (0, 1, or 2) divided by the number of ER^+^-specific eSNPs included for that sample. The resulting eSNP risk score was used to evaluate the ability of ER^+^-specific eSNPs to discriminate between premalignant lesions that subsequently progressed to malignancy and those that remained non-malignant during the observation period.

To further determine whether ER^+^-specific eSNP risk alleles were preferentially associated with progression to malignancy, we calculated, for each eSNP, the log odds ratio (log OR) comparing the odds of progression among individuals carrying the risk allele with those among individuals not carrying the risk allele. The distribution of log ORs for ER^+^-specific eSNPs was then compared with that obtained for matched random SNPs to assess whether ER^+^-specific eSNPs showed stronger associations with malignant progression than expected by chance.

### Association of eSNP genotypes with cellular states

To assess whether cell type-associated eSNPs were associated with variation in cellular states, we quantified the activity of each cell state across TCGA ER^+^ breast tumors using single-sample gene set enrichment analysis (ssGSEA). ssGSEA scores were calculated from the corresponding cell state marker-gene sets using the GSVA package in R. For each cell type-associated eSNP, we performed linear regression to assess the association between eSNP genotype and the ssGSEA score of each cellular state within the corresponding cell type, adjusting for patient age and tumor purity (Equation 2). eSNP genotype was represented as the risk-allele dosage (0, 1, or 2), such that the regression coefficient represents the change in the cellular-state ssGSEA score associated with each additional copy of the risk allele.

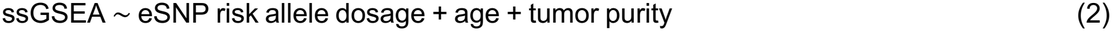

### Identification of potential TF-binding sites associated with gained and lost eSNPs

To identify transcription factor binding sites (TFBSs) potentially affected by gained and lost eSNPs, we used FIMO^53^ to scan 100-bp sequences centered on each eSNP for vertebrate transcription factor motifs obtained from the JASPAR^54^, CIS-BP^55^, SwissRegulon^56^, HOCOMOCO^57^, and UniPROBE^58^ databases. Only motif matches overlapping the central nucleotide of each 100-bp sequence, corresponding to the eSNP position in the foreground sequences, were retained for subsequent analysis.

For motif enrichment analysis, background sequences were generated using a third-order Markov model parameterized from the corresponding foreground sequences to preserve local sequence composition. The same motif-scanning procedure and central-position criterion were applied to both foreground and background sequences. Enrichment of individual TF motifs in the eSNP sequences relative to the background sequences was assessed using Fisher’s exact test. To minimize allele-dependent ascertainment bias, both allelic versions of each eSNP-centered sequence, containing either the reference or alternate allele, were included in the motif analysis.

## Data availability

The SNP data are available at 1000 Genome Project (phase 3)^59^ (https://www.internationalgenome.org/data-portal/data-collection/phase-3). The HMEC H3K27ac and DHS peaks used to train an enhancer model were obtained from NIH Roadmap Epigenomics Mapping Consortium^45^ (https://egg2.wustl.edu/roadmap/web_portal/). The H3K27ac data of six breast cancer patients for allelic imbalance analysis can be found at GSE231482. The ER ChIP-seq data of 10 ER^+^ breast tumors for allelic imbalance analysis can be found at GSE99680. The gene expression profile of H1 embryonic stem cell line was obtained from NIH Roadmap Epigenomics Mapping Consortium^45^ (https://egg2.wustl.edu/roadmap/web_portal/). The 78 PRS SNPs were obtained from the previously published study^10^. Of the 89 variants included in the original PRS, rare variants and insertion/deletion variants (indels) were excluded, resulting in a final set of 78 common SNPs used in our analysis. The genotypes of breast cancer cases and controls with African ancestry were obtained from African Ancestry Breast Cancer Genetic (AABCG) consortium^17^ (16,564 cases, 16,590 controls). The genotypes of breast tumors in TCGA^51^ are available at dbGap phs000178.v11.p8 [https://www.ncbi.nlm.nih.gov/projects/gap/cgi-bin/study.cgi?study_id=phs000178.v11.p8].

Genotype data for ER^+^ breast lesions with and without subsequent progression to malignancy were obtained from the Human Tumor Atlas Network (HTAN)^23,24^ and are available through dbGaP under accession phs002371.v9.p2.c1.[https://www.ncbi.nlm.nih.gov/projects/gap/cgi-bin/study.cgi?study_id=phs002371.v9.p2]. Access to individual level genotype, sequencing data and detailed phenotype data deposited in dbGap requires permission by dbGap. The human GRCh37 (hg19) reference genome is used throughout the study. Single-cell RNA-seq data from primary breast tumors were obtained from GSE176078^25^. We restricted the analysis to the 11 ER^+^ breast tumors included in this study. Clinical data for TCGA PrCa can be downloaded from PanCanAtlas (https://gdc.cancer.gov/about-data/publications/pancanatlas). Gene expression data for TCGA breast cancer patients are available from the toil-hub of UCSC-Xena browser (https://xenabrowser.net/datapages/?dataset=TcgaTargetGtex_rsem_gene_tpm&host=https%3A%2F%2Ftoil.xenahubs.net&removeHub=https%3A%2F%2Fxena.treehouse.gi.ucsc.edu%3A443). Patient information on race, ethnicity, and/or ancestry is self-reported.

## Code Availability

The tool developed in this study for identifying eSNPs and all the codes used in processing and analysis of datasets are available are deposited at GitHub (https://github.com/hannenhalli-lab/SPARK-BC/tree/main).

## Acknowledgements

This work used the computational resources of the NIH HPC Biowulf cluster. This research was supported in part by the Intramural Research Program of the National Cancer Institute, National Institutes of Health (ZIABC011979 to S.H.), and by National Cancer Institute grant R01CA202981 (to W.Z.). The results shown here are in whole or part based upon data generated by the TCGA Research Network: https://www.cancer.gov/tcga.

## Supplementary Information

### Supplementary Figures

**Figure S1.**
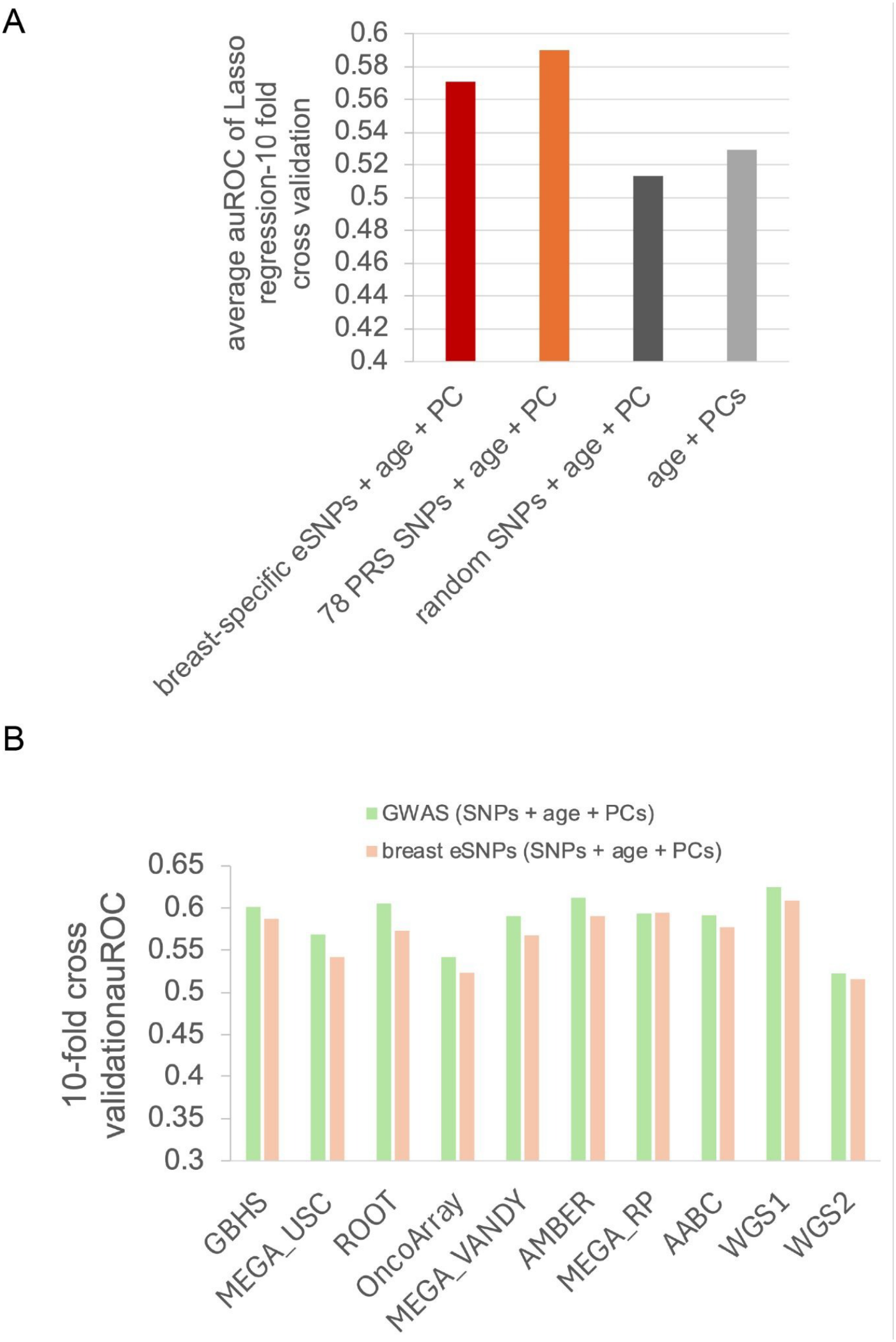
Predictive performance of prioritized eSNP sets across the African Ancestry Breast Cancer Genetics (AABCG) Consortium. **A,** Predictive performance of prioritized eSNP sets for breast cancer case–control status in the full AABCG^17^ cohort (16,564 cases and 16,590 controls). Breast-specific eSNPs achieved an auROC of 0.571, compared with an auROC of 0.590 for established breast cancer GWAS SNPs. **B,** Predictive performance of breast-specific eSNPs and established breast cancer GWAS SNPs across individual cohorts within the AABCG Consortium. Performance was evaluated using the area under the receiver operating characteristic curve (auROC). The auROC for each SNP set is shown for each study.

**Figure S2.**
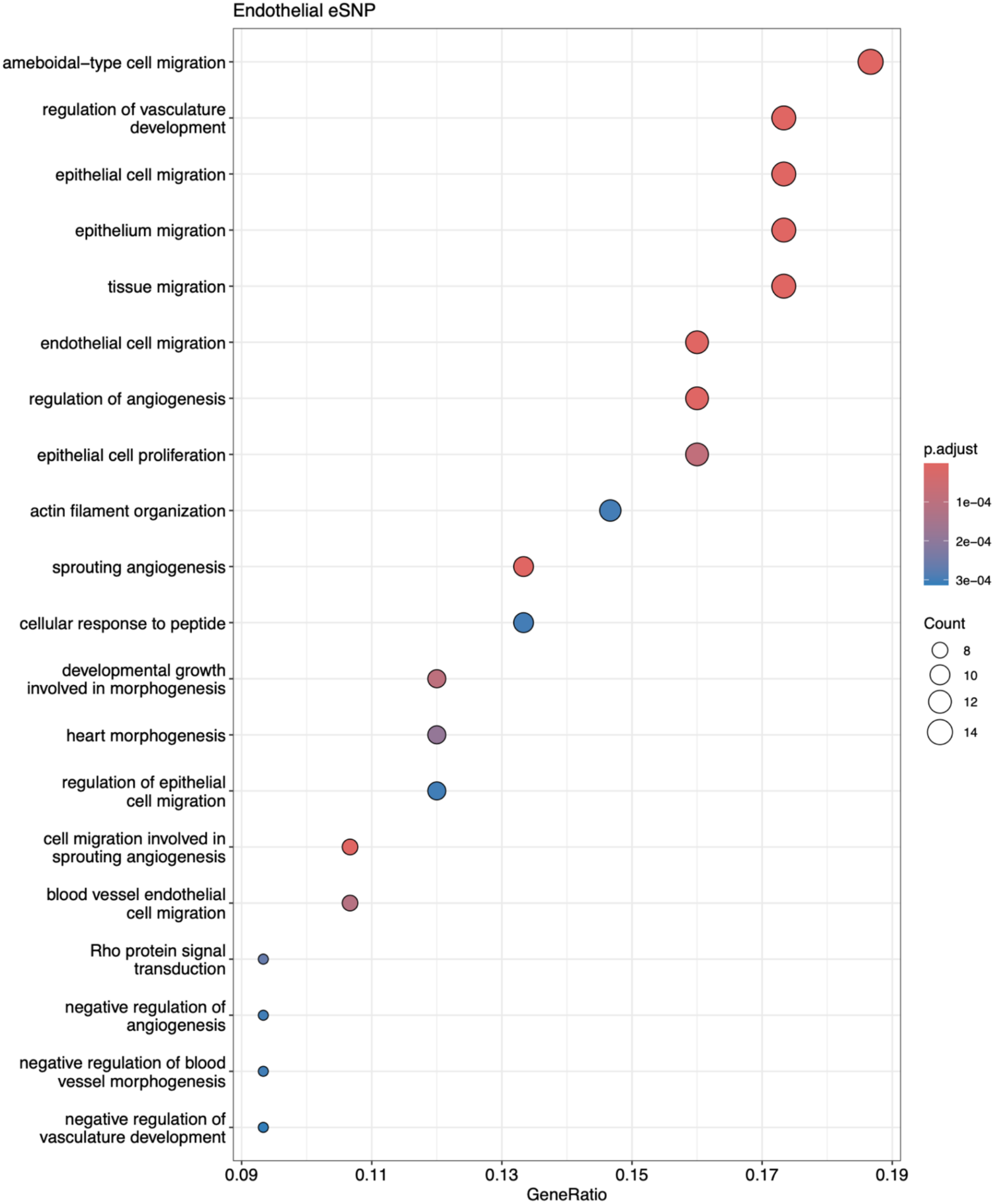
GO biological processes enriched among genes associated with Endothelial-associated eSNPs. Endothelial eSNP-associated genes were predominantly enriched for processes related to angiogenesis and extracellular matrix/structure organization. GO enrichment was performed using clusterProfiler, and *P*-values were adjusted for multiple testing using the Benjamini–Hochberg method.

**Figure S3.**
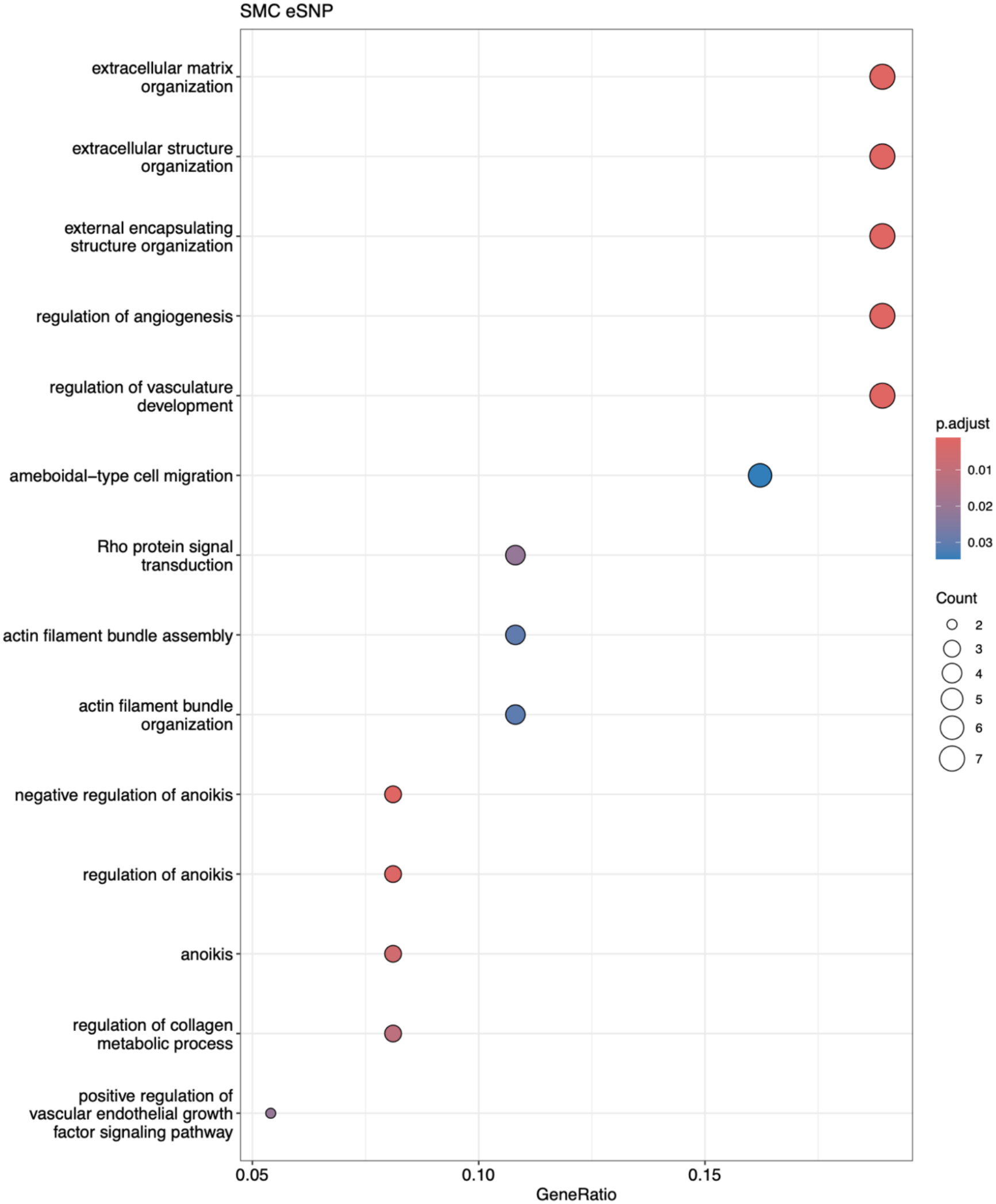
GO biological processes enriched among genes associated with SMC-associated eSNPs. SMC eSNP-associated genes were predominantly enriched for processes related to angiogenesis and extracellular matrix/structure organization. GO enrichment was performed using clusterProfiler, and *P*-values were adjusted for multiple testing using the Benjamini–Hochberg method.

**Figure S4.**
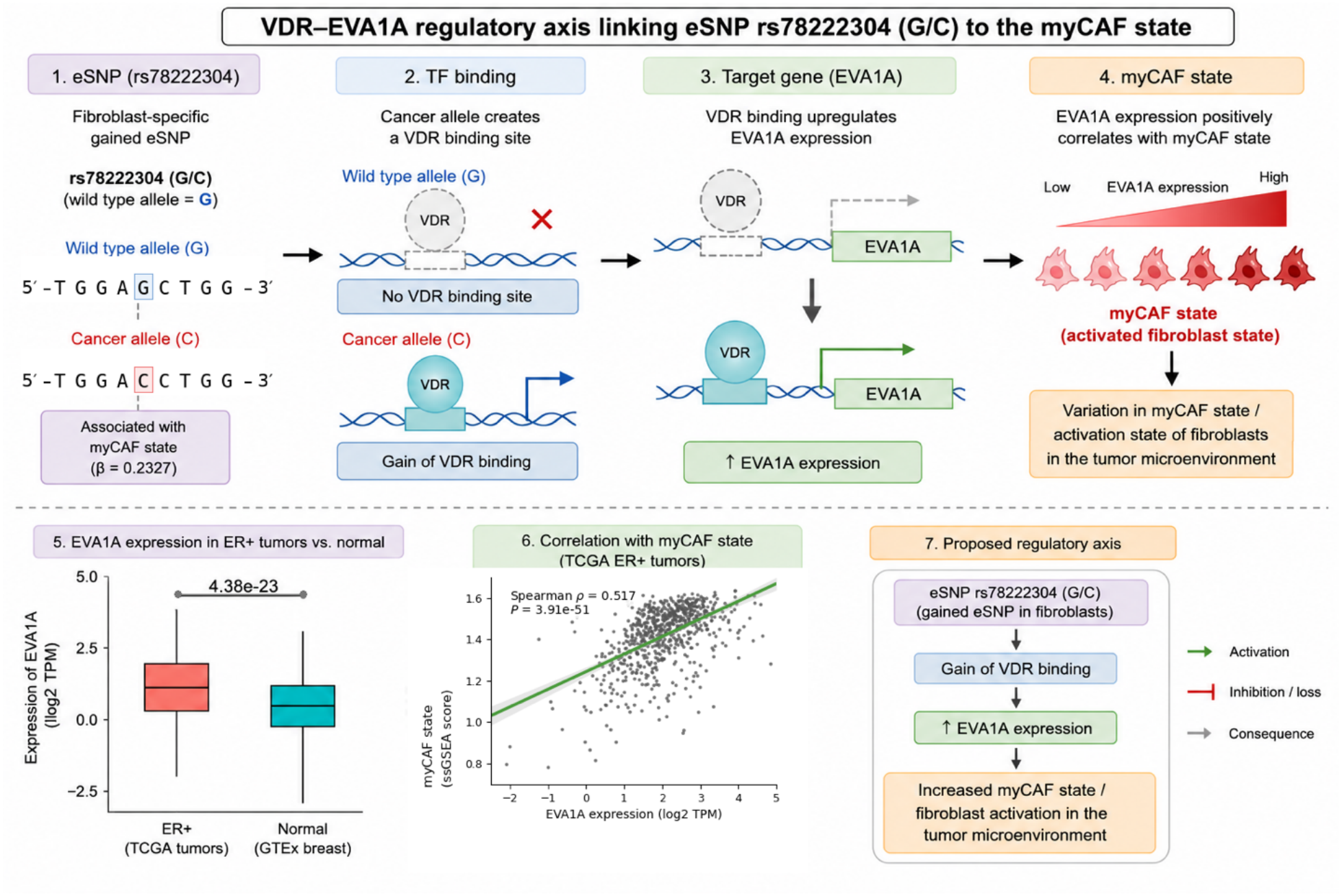
Proposed VDR–EVA1A regulatory axis linking the gained eSNP rs78222304 to the myCAF state in ER^+^ breast cancer. Schematic representation of a potential regulatory mechanism connecting inherited regulatory variation to the myCAF state in the ER^+^ breast tumor microenvironment. rs78222304 was identified as a fibroblast-associated gained eSNP associated with the myCAF state. rs78222304 risk-allele dosage was positively associated with the myCAF ssGSEA score (β = 0.2327, p-value = 2.69e-5). Substitution of the non-risk allele (G) with the risk allele (C) is predicted to increase enhancer activity and VDR binding. *EVA1A* was identified as a putative target gene of the rs78222304-containing regulatory region. *EVA1A* expression was higher in ER^+^ breast tumors than in normal breast tissue and was positively correlated with the myCAF ssGSEA score across TCGA ER^+^ breast tumors (Spearman ρ = 0.517, *P* < 2.2 × 10⁻¹⁶). Together, these observations support a potential regulatory model in which allele-dependent modulation of VDR binding at rs78222304 may alter *EVA1A* regulation and contribute to variation in the myCAF state within ER^+^ breast tumors.

## References

1. Hu, C. et al. A Population-Based Study of Genes Previously Implicated in Breast Cancer. N Engl J Med 384, 440–451 (2021).

2. Breast Cancer Association, C., et al. Breast Cancer Risk Genes - Association Analysis in More than 113,000 Women. N Engl J Med 384, 428–439 (2021).

3. Michailidou, K. et al. Association analysis identifies 65 new breast cancer risk loci. Nature 551, 92–94 (2017).

4. Zhang, H. et al. Genome-wide association study identifies 32 novel breast cancer susceptibility loci from overall and subtype-specific analyses. Nat Genet 52, 572–581 (2020).

5. Shu, X. et al. Identification of novel breast cancer susceptibility loci in meta-analyses conducted among Asian and European descendants. Nat Commun 11, 1217 (2020).

6. Yang, Y. et al. Incorporating Polygenic Risk Scores and Nongenetic Risk Factors for Breast Cancer Risk Prediction Among Asian Women. JAMA Netw Open 5, e2149030 (2022).

7. Cowper-Sal lari, R. et al. Breast cancer risk-associated SNPs modulate the affinity of chromatin for FOXA1 and alter gene expression. Nat Genet 44, 1191–1198 (2012).

8. Han, Y.J. et al. An enhancer variant associated with breast cancer susceptibility in Black women regulates TNFSF10 expression and antitumor immunity in triple-negative breast cancer. Hum Mol Genet 32, 139–150 (2023).

9. Jia, G. et al. Refining breast cancer genetic risk and biology through multi-ancestry fine-mapping analyses of 192 risk regions. Nat Genet 57, 80–87 (2025).

10. Jia, G. et al. Genome-wide association analyses of breast cancer in women of African ancestry identify new susceptibility loci and improve risk prediction. Nat Genet 56, 819–826 (2024).

11. van Arensbergen, J. et al. High-throughput identification of human SNPs affecting regulatory element activity. Nat Genet 51, 1160–1169 (2019).

12. Hanahan, D. Hallmarks of Cancer: New Dimensions. Cancer Discov 12, 31–46 (2022).

13. Nieto, M.A., Huang, R.Y., Jackson, R.A. & Thiery, J.P. Emt: 2016. Cell 166, 21–45 (2016).

14. Malta, T.M. et al. Machine Learning Identifies Stemness Features Associated with Oncogenic Dedifferentiation. Cell 173, 338–354 e15 (2018).

15. Zheng, F. et al. Interpretation of cancer mutations using a multiscale map of protein systems. Science 374, eabf3067 (2021).

16. Brinton, L.A. et al. Design considerations for identifying breast cancer risk factors in a population-based study in Africa. Int J Cancer 140, 2667–2677 (2017).

17. Li, J.L. et al. Improved polygenic risk prediction models for breast cancer subtypes in women of African ancestry. Nat Genet 58, 560–569 (2026).

18. Li, S. et al. Non-coding genetic variants underlying higher prostate cancer risk in men of African ancestry. Nat Commun 16, 10202 (2025).

19. Awasthi, S. et al. Comparative Genomics Reveals Distinct Immune-oncologic Pathways in African American Men with Prostate Cancer. Clin Cancer Res 27, 320–329 (2021).

20. Jiang, P. et al. Signatures of T cell dysfunction and exclusion predict cancer immunotherapy response. Nat Med 24, 1550–1558 (2018).

21. Hanahan, D. & Weinberg, R.A. Hallmarks of cancer: the next generation. Cell 144, 646–74 (2011).

22. Folkman, J. Tumor angiogenesis: therapeutic implications. N Engl J Med 285, 1182–6 (1971).

23. Rozenblatt-Rosen, O. et al. The Human Tumor Atlas Network: Charting Tumor Transitions across Space and Time at Single-Cell Resolution. Cell 181, 236–249 (2020).

24. de Bruijn, I. et al. Sharing data from the Human Tumor Atlas Network through standards, infrastructure and community engagement. Nat Methods 22, 664–671 (2025).

25. Wu, S.Z. et al. A single-cell and spatially resolved atlas of human breast cancers. Nat Genet 53, 1334–1347 (2021).

26. Liu, Y. et al. AP-1 blockade in breast cancer cells causes cell cycle arrest by suppressing G1 cyclin expression and reducing cyclin-dependent kinase activity. Oncogene 23, 8238–46 (2004).

27. Shen, Q. et al. The AP-1 transcription factor regulates breast cancer cell growth via cyclins and E2F factors. Oncogene 27, 366–77 (2008).

28. Wang, C. et al. Estrogen induces c-myc gene expression via an upstream enhancer activated by the estrogen receptor and the AP-1 transcription factor. Mol Endocrinol 25, 1527–38 (2011).

29. Kong, S.L., Li, G., Loh, S.L., Sung, W.K. & Liu, E.T. Cellular reprogramming by the conjoint action of ERalpha, FOXA1, and GATA3 to a ligand-inducible growth state. Mol Syst Biol 7, 526 (2011).

30. Theodorou, V., Stark, R., Menon, S. & Carroll, J.S. GATA3 acts upstream of FOXA1 in mediating ESR1 binding by shaping enhancer accessibility. Genome Res 23, 12–22 (2013).

31. Lujano Olazaba, O., Farrow, J. & Monkkonen, T. Fibroblast heterogeneity and functions: insights from single-cell sequencing in wound healing, breast cancer, ovarian cancer and melanoma. Front Genet 15, 1304853 (2024).

32. Foster, D.S., Jones, R.E., Ransom, R.C., Longaker, M.T. & Norton, J.A. The evolving relationship of wound healing and tumor stroma. JCI Insight 3(2018).

33. Pal, B. et al. A single-cell RNA expression atlas of normal, preneoplastic and tumorigenic states in the human breast. EMBO J 40, e107333 (2021).

34. Gao, Y. et al. Cross-tissue human fibroblast atlas reveals myofibroblast subtypes with distinct roles in immune modulation. Cancer Cell 42, 1764–1783 e10 (2024).

35. Barnett, S.N. et al. An organotypic atlas of human vascular cells. Nat Med 30, 3468–3481 (2024).

36. Arcuschin, C.D. et al. Super-enhancer profiling reveals ThPOK/ZBTB7B, a CD4(+) cell lineage commitment factor, as a master regulator that restricts breast cancer cells to a luminal non-migratory phenotype. Cell Mol Life Sci 82, 397 (2025).

37. Campos, L.T. et al. Differences in transcriptional effects of 1alpha,25 dihydroxyvitamin D3 on fibroblasts associated to breast carcinomas and from paired normal breast tissues. J Steroid Biochem Mol Biol 133, 12–24 (2013).

38. Milani, C. et al. Transcriptional effects of 1,25 dihydroxyvitamin D(3) physiological and supra-physiological concentrations in breast cancer organotypic culture. BMC Cancer 13, 119 (2013).

39. Kanwal, B. et al. The Effects of Vitamin D on the Breast Cancer Tumor Microenvironment. Cancers (Basel) 17(2025).

40. Labedz, N. et al. Dual effect of vitamin D(3) on breast cancer-associated fibroblasts. BMC Cancer 24, 209 (2024).

41. Schuler, L.A. & Murdoch, F.E. Endogenous and Therapeutic Estrogens: Maestro Conductors of the Microenvironment of ER+ Breast Cancers. Cancers (Basel) 13(2021).

42. El Bairi, K., et al. The tale of TILs in breast cancer: A report from The International Immuno-Oncology Biomarker Working Group. NPJ Breast Cancer 7, 150 (2021).

43. Massa, D. et al. Immune and gene-expression profiling in estrogen receptor low and negative early breast cancer. J Natl Cancer Inst 116, 1914–1927 (2024).

44. Voorwerk, L. et al. Immune landscape of breast tumors with low and intermediate estrogen receptor expression. NPJ Breast Cancer 9, 39 (2023).

45. Kundaje, A. et al. Integrative analysis of 111 reference human epigenomes. Nature 518, 317–30 (2015).

46. Zhou, J. et al. Deep learning sequence-based ab initio prediction of variant effects on expression and disease risk. Nat Genet 50, 1171–1179 (2018).

47. BD, V.d.A.G.O.C. Genomics in the Cloud: Using Docker, GATK, and WDL in Terra. In O’Reilly Media (2020).

48. Sim, N. et al. TWEAK/Fn14 signalling driven super-enhancer reprogramming promotes pro-metastatic metabolic rewiring in triple-negative breast cancer. Nat Commun 15, 5638 (2024).

49. Chi, D. et al. Estrogen receptor signaling is reprogrammed during breast tumorigenesis. Proc Natl Acad Sci U S A 116, 11437–11443 (2019).

50. McLean, C.Y. et al. GREAT improves functional interpretation of cis-regulatory regions. Nat Biotechnol 28, 495–501 (2010).

51. Cancer Genome Atlas, N. Comprehensive molecular portraits of human breast tumours. Nature 490, 61–70 (2012).

52. Das, S. et al. Next-generation genotype imputation service and methods. Nat Genet 48, 1284–1287 (2016).

53. Bailey, T.L. et al. MEME SUITE: tools for motif discovery and searching. Nucleic Acids Res 37, W202–8 (2009).

54. Mathelier, A. et al. JASPAR 2014: an extensively expanded and updated open-access database of transcription factor binding profiles. Nucleic Acids Res 42, D142–7 (2014).

55. Weirauch, M.T. et al. Determination and inference of eukaryotic transcription factor sequence specificity. Cell 158, 1431–43 (2014).

56. Pachkov, M., Erb, I., Molina, N. & van Nimwegen, E. SwissRegulon: a database of genome-wide annotations of regulatory sites. Nucleic Acids Res 35, D127–31 (2007).

57. Kulakovskiy, I.V. et al. HOCOMOCO: expansion and enhancement of the collection of transcription factor binding sites models. Nucleic Acids Res 44, D116–25 (2016).

58. Hume, M.A., Barrera, L.A., Gisselbrecht, S.S. & Bulyk, M.L. UniPROBE, update 2015: new tools and content for the online database of protein-binding microarray data on protein-DNA interactions. Nucleic Acids Res 43, D117–22 (2015).

59. Auton, A. et al. A global reference for human genetic variation. Nature 526, 68–74 (2015).

